# Ser305 chemistry enables designed tau peptides to access disease-relevant fibril architectures

**DOI:** 10.64898/2026.11.29.769990

**Authors:** Austin DuBose, Hongwei Zhang, Katelyn Ernst, Jackson Sheppard, Samuel Lobo, Andrew P. Longhini, Vishnu Vijayan, Danielle Qin, Hannah Weber, M. Scott Shell, Joan-Emma Shea, Kenneth S. Kosik, Songi Han, Yang Yang

**Affiliations:** Department of Chemistry, Northwestern University, Evanston, IL 60208, USA; Department of Structural Biology, Van Andel Institute, 333 Bostwick Avenue NE, Grand Rapids, MI 49503, USA; Van Andel Institute Graduate School, 333 Bostwick Avenue NE, Grand Rapids, MI 49503, USA; Department of Chemistry and Biochemistry, University of California, Santa Barbara, CA 93106, USA; Department of Chemical Engineering, University of California, Santa Barbara, CA 93106, USA; Neuroscience Research Institute, University of California, Santa Barbara, CA 93106, USA; Department of Physics, University of California, Santa Barbara, CA 93106, USA; Department of Molecular, Cellular and Developmental Biology, University of California, Santa Barbara, CA 93106, USA

## Abstract

Tau adopts distinct amyloid folds across neurodegenerative diseases, yet the molecular feature that selects among 4R tauopathy fibril folds is unknown. Ser305, immediately N-terminal to PHF6 (^306^VQIVYK^311^), is a site of frontotemporal mutations, phosphorylation and splicing. In jR2R3-P301L peptides varied only at 305, cryo-electron microscopy shows that one side chain redirects the same sequence into different packing solutions: one S305I polymorph reproduces the brain-derived MAPT S305I and LNT architectures, S305N forms an extended antiparallel protofilament with locally Pick-like PHF6 packing, and pS305 a charge-rich assembly specific to acidic conditions. H299 protonation, by contrast, gates how readily assembly proceeds rather than which fold forms. Each fold orients the PHF6 hydrophobic face differently relative to R2, the feature that distinguishes patient-derived 4R folds, and each fibril preferentially recruits its own monomer. Together, the R2/R3 junction carries enough chemical information to specify a disease-relevant tau fold, a chemical blueprint for engineering and predicting tauopathy architectures.

## Introduction

Tau aggregation in 4R tauopathies, including Progressive Supranuclear Palsy (PSP), Corticobasal Degeneration (CBD), Argyrophilic Grain Disease (AGD), Globular Glial Tauopathy (GGT) and Limbic-predominant Neuronal inclusion body 4R Tauopathy (LNT), produces clinically and neuropathologically distinct diseases from an identical primary sequence (**Fig. 1a**). Electron cryo-microscopy has shown that each tauopathy is associated with a characteristic fibril architecture reproduced faithfully in patient tissue,^1^ providing the basis for a structure-based classification of tauopathies.^2–5^ The determinants that select among them remain unknown.

**Fig. 1.**
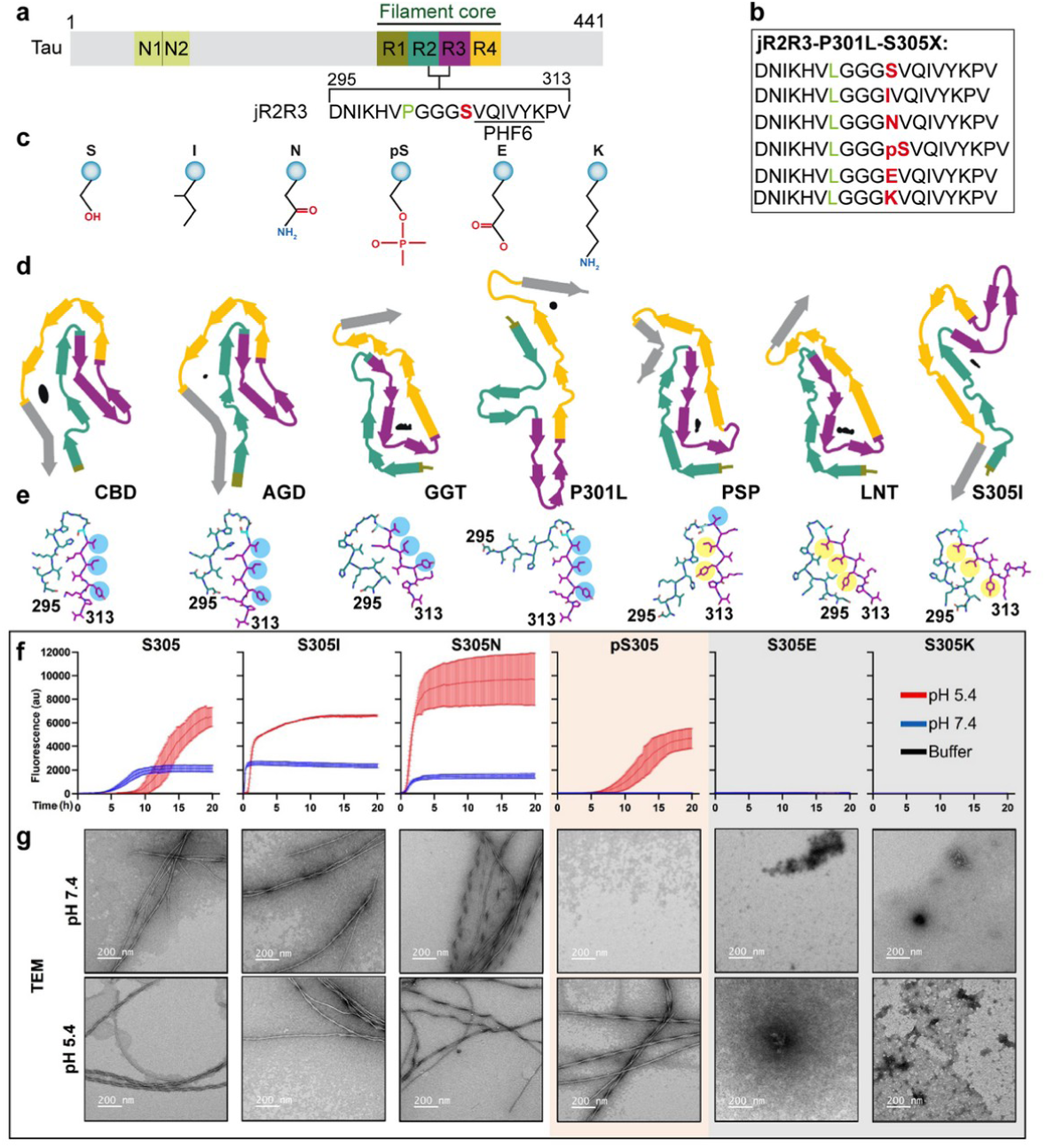
S305 chemistry reshapes the assembly landscape of jR2R3-P301L. a, Domain organization of 2N4R tau showing the microtubule-binding repeats (R1–R4), the filament-core region and the jR2R3 segment used in this study (residues 295–313). The jR2R3-P301L sequence is shown below, with P301L, S305 and the PHF6 motif (^306^VQIVYK^3^^11^) indicated. **b,** Sequences of the six jR2R3-P301L peptides containing Ser, Ile, Asn, phosphoserine (pS), Lys or Glu at residue 305 (in red). **c,** Chemical structures of the corresponding side chains or post-translational modification at position 305, with nitrogen in blue and oxygen in red. **d,** Cross-sectional views of representative brain-derived 4R tau filament folds from corticobasal degeneration (CBD; PDB 6TJO), argyrophilic grain disease (AGD; PDB 7P6D), globular glial tauopathy (GGT; PDB 7P66), MAPT P301L (P301L; PDB 9GG0), progressive supranuclear palsy (PSP; PDB 7P65), limbic-predominant neuronal inclusion body 4R tauopathy (LNT; PDB 7P6A) and MAPT S305I Type I (S305I; PDB 10IJ). R1 in dark green, R2 in cyan, R3 in magenta, R4 in yellow and C-terminus in grey. The R2/R3 junction is circled. **e,** Enlarged stick representations of the corresponding circled jR2R3 regions in d, highlighting S305 and PHF6 and illustrating differences in local PHF6 packing among the disease-derived folds. V306, I308 and Y310 are circled in blue or yellow to indicate outward or inward-facing orientations within the jR2R3 region, respectively. **f,** Thioflavin-T fluorescence time courses for the six S305 variants at pH 7.4 and 5.4. Lines show the mean and shaded regions indicate s.d. of replicate wells; buffer-only controls are shown in black. Variants are grouped according to assembly at both pH values, preferential assembly under acidic conditions, or lack of detectable assembly under the conditions tested. **g,** Representative negative-stain electron micrographs showing the fibril morphologies of the corresponding variants. Scale bars, 200 nm.

A major amyloid-forming element within the shared fibril core is PHF6 (^306^VQIVYK^311^), which is necessary for assembly and has been used to organize tau strains.^6,7^ PHF6 located at the R2/R3 junction (jR2R3) forms the strand-loop-strand motif common to every known 4R tauopathy fold (**Fig. 1b**). Across disease-derived structures, PHF6 generally adopts an extended β-conformation, but its local backbone trajectory, side-chain orientation and packing interactions vary substantially (**Fig. 1d,e**). Hydrophobic residues within PHF6 can participate in distinct intra- and inter-protofilament contacts with neighboring R2 residues, suggesting that the chemical environment surrounding PHF6 may influence which packing arrangements are accessible.

Residue S305 lies immediately N-terminal to PHF6 and is therefore positioned to alter the local chemical environment of this amyloid-forming segment (**Fig. 1a–c**). Missense substitutions at this site are associated with divergent tauopathies: S305I with an early-onset 4R tauopathy whose neuropathology is AGD-like,^8^ although its filament structure differs from the AGD fold,^9^ and S305N^10^ associated with Pick-like bodies composed of 4R tau.^11,12^ The S305 codon is also affected by disease-associated synonymous variation that alters tau splicing.^13,14^ In addition, phosphorylation at S305 provides a chemically distinct perturbation by introducing a bulky negative charge immediately adjacent to PHF6.^15,16^ These modifications span hydrophobic, polar and electrostatic chemistries, making S305 an informative position from which to probe how local side-chain chemistry reshapes tau fibril packing.

We have developed an innovative approach using a 19-residue jR2R3-P301L peptide that spans residues 295–313 as a tractable system for probing the structural changes tau undergoes in neurodegeneration. The method relies on short tau peptides, derived from jR2R3-P301L, capable of both fibrillization *in vitro* and seeding in cells in contrast to the widely studied PHF6 hexapeptide capable of fibrillization but not seeding.^17^ Previous work reported that jR2R3-P301L fibrillized into strand-loop-strand structure characteristic of 4R tauopathies and that substitution at residue 305 can strongly alter fibril formation and full-length tau aggregation in cells.^18,19^ The presence of the P301L mutation in the peptide destabilized the local structure and exposed PHF6 for aggregation competence.^19^ This system therefore provides a controlled framework for testing how defined changes in local chemistry alter fibril architecture.

We have focused on S305 because we previously observed that replacing the serine of 4R tau with a lysine from the corresponding position in the first repeat of 3R tau markedly reduced seeding induced by the 19-residue peptide consistent with the requirement for a 4R structure to induce 4R specific seeding.^18^ The peptide is held aggregation-incompetent by a β-hairpin that sequesters PHF6,^20^ closed by a pinch across V300–S305 and a clamp across K298–Q307, both of which must open before it can stack;^19^ S305 is one end of that pinch and V300, the other. The pinch is also flanked by H299, the only titratable residue in the segment, whose imidazole has a pKa of 6.3 in solution.^21^

Here we systematically designed a panel of S305 variants spanning hydrophobic, polar, charged and phosphorylated side chains (**Fig. 1b–d**) and follow the consequences by aggregation kinetics at two pH values, cryo-EM of fibrils, molecular simulations, and seeding experiments *in vitro* and in cells. S305I, S305N and pS305 each produce distinct fibril architectures, whereas S305K and S305E show no detectable fibril formation under the conditions tested. Cryo-EM reveals that S305I accesses an architecture closely related to brain-derived MAPT S305I and LNT folds, S305N forms an extended antiparallel protofilament with a central polar hydrogen-bonding network and local Pick-like PHF6 packing, and phosphorylation reorganizes electrostatic and hydrophobic interactions around the R2/PHF6 junction. Together with simulations and seeding experiments, these findings establish how chemistry at S305 can reshape the accessible tau fibril landscape and bias the sequence toward disease-relevant structural states.

## Results

### Chemical design at S305 reshapes the tau peptide aggregation behavior

S305 lies immediately N-terminal to the aggregation-driving PHF6 motif (^306^VQIVYK^311^) at the junction between the R2 and R3 microtubule-binding repeats (**Fig. 1a**), and is subject to disease-associated mutations, alternative splicing, and phosphorylation. To isolate the contribution of local chemistry at this position, we used the previously described 19-residue jR2R3-P301L peptide spanning residues 295–313, which preserves the R2/R3 junction and forms ordered, seeding-competent amyloid fibrils.^19^ We designed a panel in which residue 305 was varied across hydrophobic (S305I), polar (S305N), positively charged (S305K), negatively charged (S305E) and phosphorylated (pS305) side chains, alongside the unmodified serine (**Fig. 1b, c**).

To place these designs in the context of disease-associated tau structures, we compared the jR2R3 region across brain-derived 4R tau filament folds from CBD, AGD, PSP, GGT and LNT (**Fig. 1d, e, and Extended Data Fig. 1**). Despite their distinct overall architectures, these folds all incorporate the R2/R3 junction into the amyloid core. PHF6 adopts an extended cross-β conformation, while its local backbone trajectory and side-chain packing vary substantially among the different folds. In particular, hydrophobic residues within PHF6 participate in distinct intra- and inter-protofilament contacts together with residues from the adjacent R2 region. We therefore asked whether changing the chemistry immediately adjacent to PHF6 is sufficient to bias the assembly landscape of this minimal sequence.

We first compared aggregation of the six peptides at 25 µM by Thioflavin T (ThT) fluorescence at pH 7.4 and pH 5.4 (**Fig. 1f**), with additional measurements at pH 8.4, 6.4 and 4.4 shown in Extended Data Fig. 2, and the accompanying source data. S305, S305I, and S305N formed abundant filaments at both pH’s, although their aggregation kinetics and final ThT amplitudes differed between conditions. pS305 formed detectable fibrils only under acidic conditions, whereas S305K and S305E showed no detectable fibril formation under either condition tested.

Negative-stain transmission electron microscopy (ns-TEM) further revealed distinct morphologies among the aggregation-competent variants. S305 and S305I under pH 7.4 preparations were better separated with uniform twists. S305N formed narrower fibrils only at pH 5.4 and its pH 7.4 material was heterogenous and bundled (Supplementary Note 1). pS305 only assembled at pH 5.4 and produced prominent laterally associated assemblies, while S305K and S305E produced no fibrillar material at either pH (**Fig. 1g**). These results show that changing the chemistry of a single residue immediately adjacent to PHF6 strongly alters aggregation propensity, pH sensitivity and higher-order fibril morphology. Because these measurements do not define the underlying molecular architectures, we next determined the fibril structures of S305I, S305N and pS305 variants by cryo-EM.

### The S305I peptide forms polymorphic fibrils including a human disease-like architecture

Cryo-EM analysis of S305I revealed pronounced structural polymorphism. Four filament types were identified, comprising 7.3%, 19.9%, 47.5% and 25.3% of the particle population (**Fig. 2a, b**). Three were resolved well enough to build atomic models *de novo*, at 3.31 Å (Type I), 2.90 Å (Type II) and 2.36 Å (Type III) (**Fig. 2c–f; Extended Data Fig. 3-4 and Supplementary Table 1**); Type IV comprises the Type III protofilament with one additional protofilament and was not modelled separately. Despite arising from the same 19-residue sequence, the types adopt distinct protofilament organizations and higher-order assemblies. In each, I305 is buried within the fibril core and contributes to the hydrophobic packing around PHF6 (**Fig. 2g–i**), but the geometry of that packing differs between them. In Type I, I297 and V300 from R2 pack together with V306, I308 and Y310 to form a compact hydrophobic core.^22^ In Type II the same residues are apposed, with the side chains lying between the sheets. In Types III and IV the packing is redistributed into two interfaces: a primary cluster involving L301 and the PHF6 hydrophobic residues, and a second, inter-protofilament interface involving I305, I297′ and V300′. The polymorphs therefore preserve the amyloid cross-β scaffold while reorganizing the lateral hydrophobic contacts that define the filament cross-section.

**Fig. 2.**
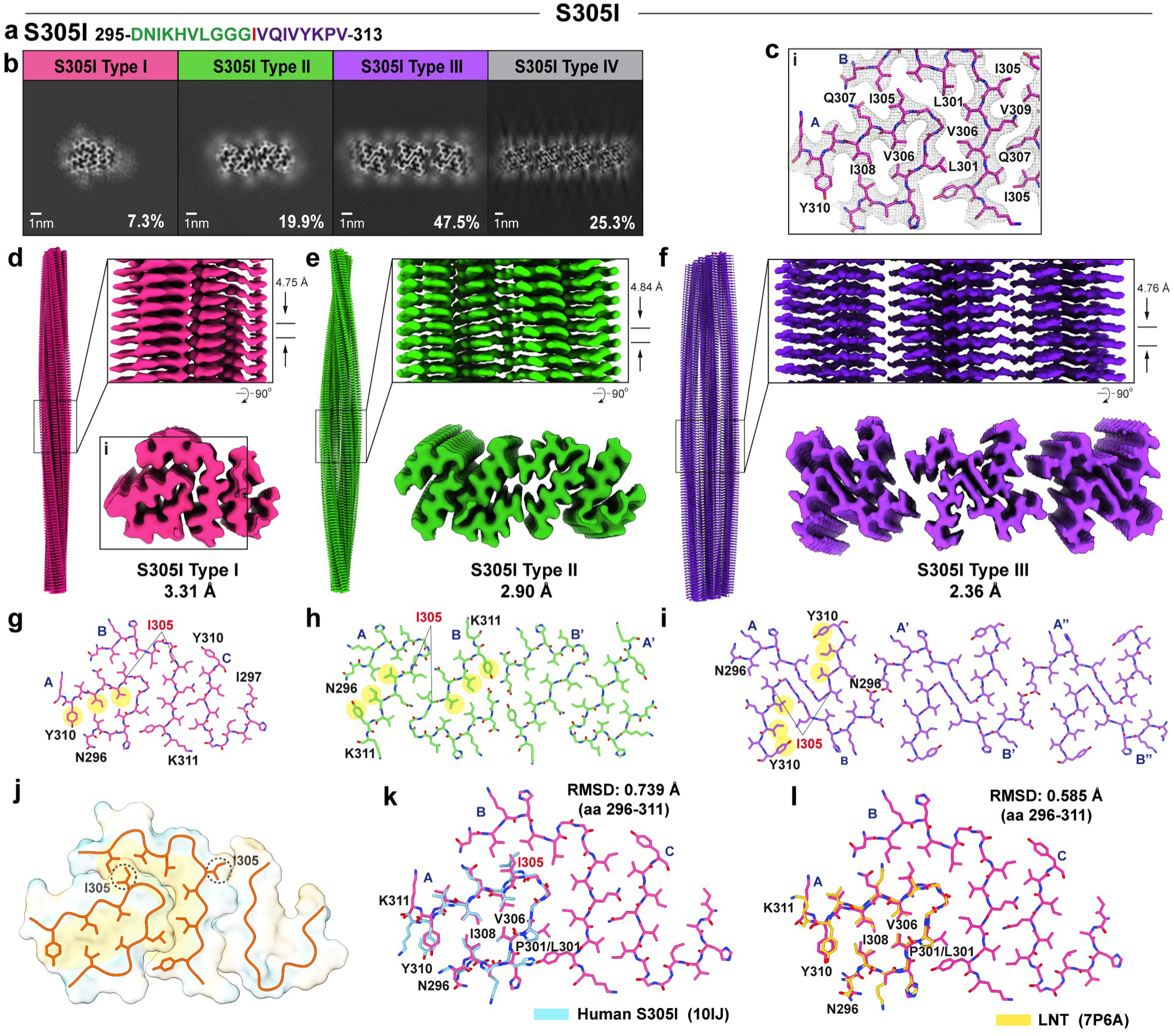
Cryo-EM structures of S305I jR2R3-P301L fibrils reveal polymorphism and a disease-like fold. a, Sequence of the 19-residue jR2R3-P301L S305I peptide (residues 295–313), with I305 and PHF6 indicated. **b,** Cross-sectional cryo-EM views of the four S305I filament polymorphs, Types I–IV, representing 7.3%, 19.9%, 47.5% and 25.3% of the particle population, respectively. Scale bars, 1 nm. **c,** Cryo-EM density of S305I Type I around the I305–PHF6 packing region, with selected residues and chains labelled. **d–f,** Cryo-EM reconstructions of S305I Types I–III at overall resolutions of 3.31, 2.90 and 2.36 Å, respectively. Each structure is shown as a filament view, a side view of the cross-β stacking, and a cross-sectional view. The helical rise between rungs is indicated. **g–i,** Atomic models of S305I Types I–III viewed down the fibril axis. V306, I308 and Y310 in PHF6 are highlighted in yellow. **j,** Surface representation of S305I Type I illustrating the distribution of hydrophobic and hydrophilic regions within the fibril cross-section; yellow shading denotes hydrophobic surfaces and cyan shading denotes hydrophilic surfaces. The side chains are shown in orange and I305 is labelled with a dashed circle, **k** and **i.** Structural superposition of S305I Type I (magenta) with the brain-derived MAPT S305I filament (PDB 10IJ in blue; k) and the LNT filament (PDB 7P6A in green; l). Superposition over residues 296–311 gives *r.m.s.d.* values of 0.739 Å and 0.585 Å, respectively.

Type I is particularly notable because its local architecture reproduces the brain-derived LNT and MAPT S305I filament folds. Superposition over residues 296–311 gives an *r.m.s.d.* (backbone) of 0.739 Å against the MAPT S305I fibril (PDB 10IJ) and 0.585 Å against the LNT fibril (PDB 7P6A) (**Fig. 2k, l**), and amyloid packing difference analysis gives APD values of 12% and 0%, respectively (**Extended Data Fig. 5a, b**). The correspondence extends beyond the backbone trajectory to the side-chain packing around PHF6 and the R2/R3 junction.^5,9^

This agreement is enabled in part by self-complementation of the jR2R3 sequence. The Type I protofilament contains a compact core strand together with an antiparallel complementary strand and an additional flanking strand (**Fig. 2g, j and Extended Data Fig. 6**); although all three contain the same 19-residue sequence, they adopt nonequivalent conformations and packing geometries within the assembly. In the patient-derived folds, the positions occupied by these additional copies are filled instead by residues from outside 295–313, drawn from elsewhere in the tau chain (**Fig. 1d**). Self-complementation therefore supplies, from additional peptide copies, the lateral packing that full-length tau supplies from its own repeat regions.

Type I is nonetheless a minority species, representing only 7.3% of the S305I population, and Type II instead resembles the parent jR2R3-P301L fold (backbone *r.m.s.d.* of 1.752 Å; **Extended Data Fig. 5e**). The minimal jR2R3 sequence therefore contains sufficient structural information to access the human S305I/LNT-like architecture, but not to make it the dominant state under these *in vitro* conditions. The coexistence of multiple S305I polymorphs further illustrates how a conserved cross-β scaffold can accommodate alternative lateral packing arrangements.

### S305N forms an extended fibril architecture with a polar hydrogen-bonding network

S305N adopted a structural packing markedly different from the compact S305I assemblies. Cryo-EM characterized three filament types, comprising 30.0%, 33.5% and 36.5% of the particle population and determined at overall resolutions of 3.1–3.9 Å (**Fig. 3a-g, Extended Data Fig. 3-4, Supplementary Table 1**). Despite their different cross-sectional appearances, all three filament types were built from the same underlying protofilament and differ in how these protofilaments associate within the higher-order fibril. The common S305N protofilament is formed by two peptide chains arranged antiparallel to one another (**Fig. 3b-d**). Each chain therefore serves as a complementary packing partner for the other, generating a two-chain protofilament with an extended interface. The cryo-EM density clearly resolves the local conformation around L301 and N305, supporting assignment of the antiparallel two-chain architecture (**Fig. 3e**).

**Fig. 3.**
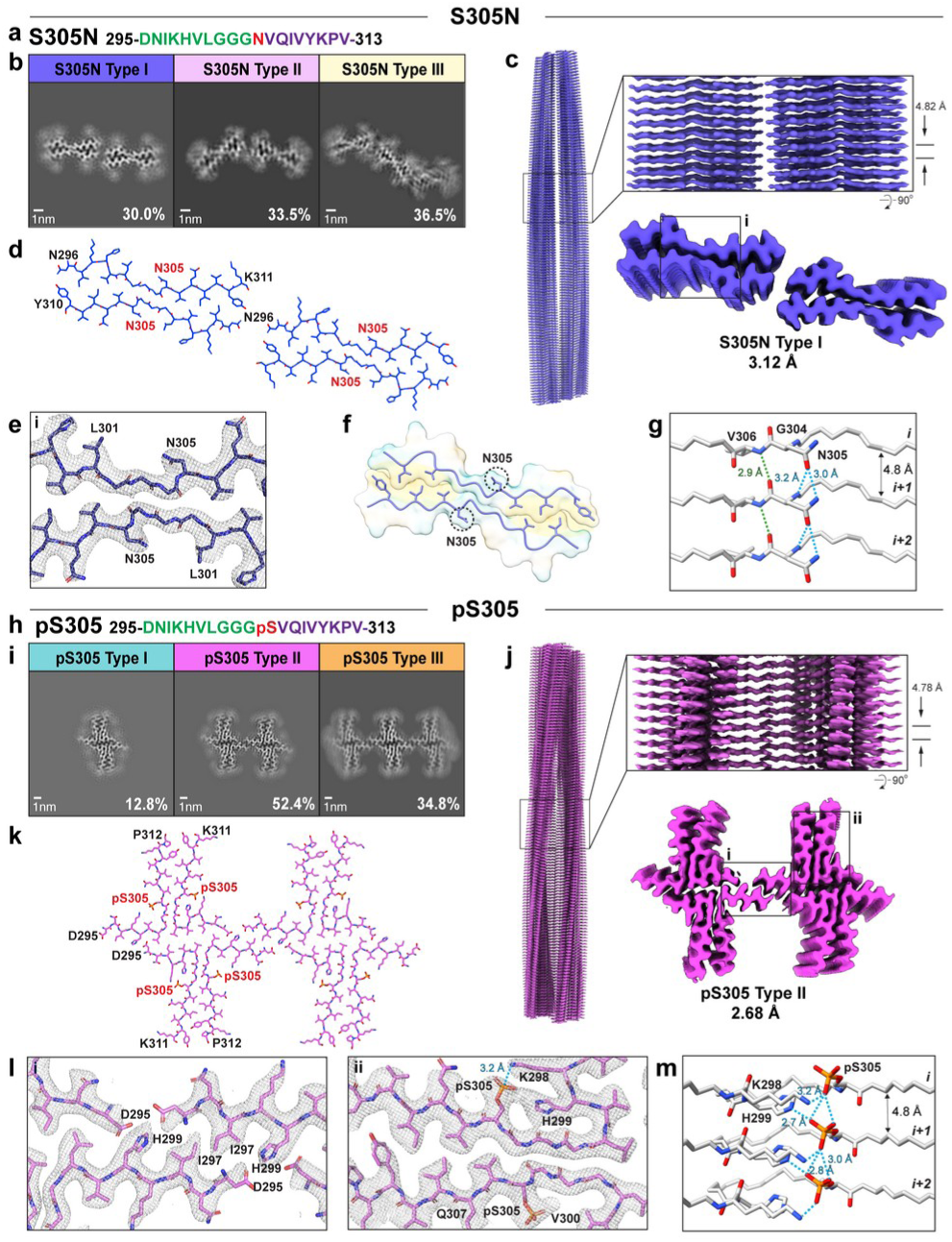
Polar and Phosphorylated S305 variants form distinct jR2R3-P301L fibril architectures. a, Sequence of the 19-residue jR2R3-P301L S305N peptide (residues 295–313), with S305N and PHF6 indicated. **b,** Cross-sectional cryo-EM views of the three S305N filament polymorphs at overall resolutions of 3.12, 3.65 and 3.90 Å, respectively. **c,** Cryo-EM map of S305N Type I with separated rungs. Cross-sectional view with a box indicates the mutation position. **d,** Atomic model of the S305N fibril viewed down the fibril axis. **e,** Cryo-EM densities around L301 and N305 according to the zoomed in view of c, showing the resolved side-chain geometry within the extended assembly. **f,** Surface representation of the S305N antiparallel assembly. Yellow shading denotes hydrophobic surface and cyan shading denotes hydrophilic surface. **g,** Side view of the cross-β stack showing the hydrogen-bonding network centred on N305. Dashed lines indicate hydrogen bonds, with measured distances shown; the ∼4.8 Å spacing between adjacent β-strand layers is indicated. **h,** Sequence of the jR2R3-P301L pS305 peptide. **i,** Cryo-EM reconstructions of pS305 Types I–III at overall resolutions of 3.00, 2.68 and 3.26 Å, respectively, shown as filament, side and cross-sectional views. Axial β-strand spacings are indicated. **j,** Cryo-EM map of pS305 Type II map and separated rungs. The boxes indicate the interfaces. **k,** Atomic models of pS305 Type II viewed down the fibril axis. **l,** Cryo-EM density around the protofilament interface and phosphorylated sides. Zoomed in densities according to j illustrate the local environment around D295, H299 and I297 (i) and around pS305, H299, V300 and Q307 (ii). **m,** Side view of the cross-β stack showing the hydrogen-bonding network centred on pS305. Dashed lines indicate hydrogen bonds, with measured distances shown; the ∼4.8 Å spacing between adjacent β-strand layers is indicated.

Across this interface, hydrophobic residues pack between the antiparallel chains, whereas the two N305 residues occupy a central polar environment (**Fig. 3f**). The complementary relationship between the chains thus couples lateral hydrophobic packing to the axial hydrogen-bonding network formed by N305 and neighboring backbone groups (**Extended Data Fig. 6**). Hydrophobic residues surrounding PHF6 are distributed across the interface between the two antiparallel peptide chains, in contrast to the compact intrachain hydrophobic clusters observed in S305I. N305, by contrast, occupies a central polar region separating these hydrophobic packing surfaces. Viewed along the side of the fibril, this central polar region extends through successive cross-β layers (**Fig. 3g**). N305 contributes hydrogen-bonding interactions through both its side chain and the peptide backbone, including contacts involving G304 and V306 in neighboring layers. These repeated interactions generate an axial polar hydrogen-bonding network centered on N305 within the otherwise hydrophobically packed antiparallel protofilament. Thus, the same 19-residue sequence can support amyloid architectures through a different balance of lateral hydrophobic packing and axial polar interactions following a single Ser-to-Asn substitution.

Within PHF6, the S305N structure closely resembles the brain-derived Pick fold, with an *r.m.s.d.* of 0.386 Å over residues 306–311 (**Extended Data Fig. 5c**). This correspondence is local because the broader jR2R3 architecture differs substantially, with an amyloid packing difference of 67% (**Extended Data Fig. 5**). Thus, S305N reproduces a disease-associated local PHF6 arrangement within a distinct overall protofilament architecture (Supplementary Note 2). Because no brain-derived filament structure has yet been determined from an S305N carrier, this structure provides a testable prediction that the S305N mutation may favor a related local PHF6 organization in full-length tau.

### Phosphorylation at Ser305 reorganizes electrostatic and lateral packing

In the ThT assay, the phosphorylated S305 (pS305) variant aggregated only under acidic conditions. The cryo-EM dataset from those filaments revealed three polymorphic filament types at resolutions of 2.7–3.3 Å (**Fig. 3h-m**, **Extended Data Fig. 3, 4, 7, and Supplementary Table 1**). All three share a common bent, half-extended protofilament conformation but differ in their higher-order association. The phosphoryl group was well resolved in the cryo-EM density (**Fig. 3k**), allowing direct visualization of its local packing environment. Within the protofilament, pS305 was incorporated into a charge-rich interaction network involving K298 and H299. Across neighboring strands, H299 also approaches D295 at the intermolecular interface. These contacts show how the phosphate is accommodated within the assembled fibril and how phosphorylation redistributes electrostatic interactions around the R2/PHF6 junction.

Phosphorylation also reorganized the lateral hydrophobic packing around PHF6, where two L-shaped complementary peptide strands pack back-to-back, with each chain serving as a complementary packing partner for the other (**Figure 3k, Extended Data Fig. 6**). Their apposition extends the lateral interaction surface and brings hydrophobic side chains of PHF6 together with the charge-rich environment formed by pS305, K298 and H299. The resulting interface therefore combines complementary hydrophobic packing with electrostatic contacts introduced by phosphorylation. The pS305 architecture also shows local similarity to the brain-derived MAPT P301L fold.^23^ Superposition of PHF6 gives an *r.m.s.d.* of 0.538 Å over residues 306–311, although the broader architectures differ (**Extended Data Fig. 5f**). Thus, phosphorylation at S305 can redirect the local R2/PHF6 packing environment toward a disease-relevant structural arrangement without reproducing the complete P301L fold.

### Monomer simulations reveal a shared H299 latch that opens on protonation

ThT fluorescence shows that pH acts differently on the fibrillization characteristics of each variant (**Fig. 1f**), and the cryo-EM fibril structures resolve H299 in two environments: coordinating an intramolecular phosphoserine and reaching D295 on an adjacent strand in pS305 fibrils (**Fig. 3k, l**). We asked whether these characteristics are already evident in the conformational ensemble of the soluble monomer. We performed replica-exchange molecular dynamics (REMD) on S305, S305I, S305N, pS305 and S305K variants with H299 neutral or protonated, and computed the side-chain contact fraction between H299 and every residue (**Fig. 4a**). In all five variants, protonation switches the preferred contact partner from V300, the C-terminal neighbor of H299, to I297, two residues upstream. In pS305, contacts with G303, G304 and pS305 appear only upon protonation. For pS305 this reproduces, in the soluble monomer, the intramolecular H299–pS305 contact resolved in the pS305 fibril (Fig. 3k, l).

**Fig. 4.**
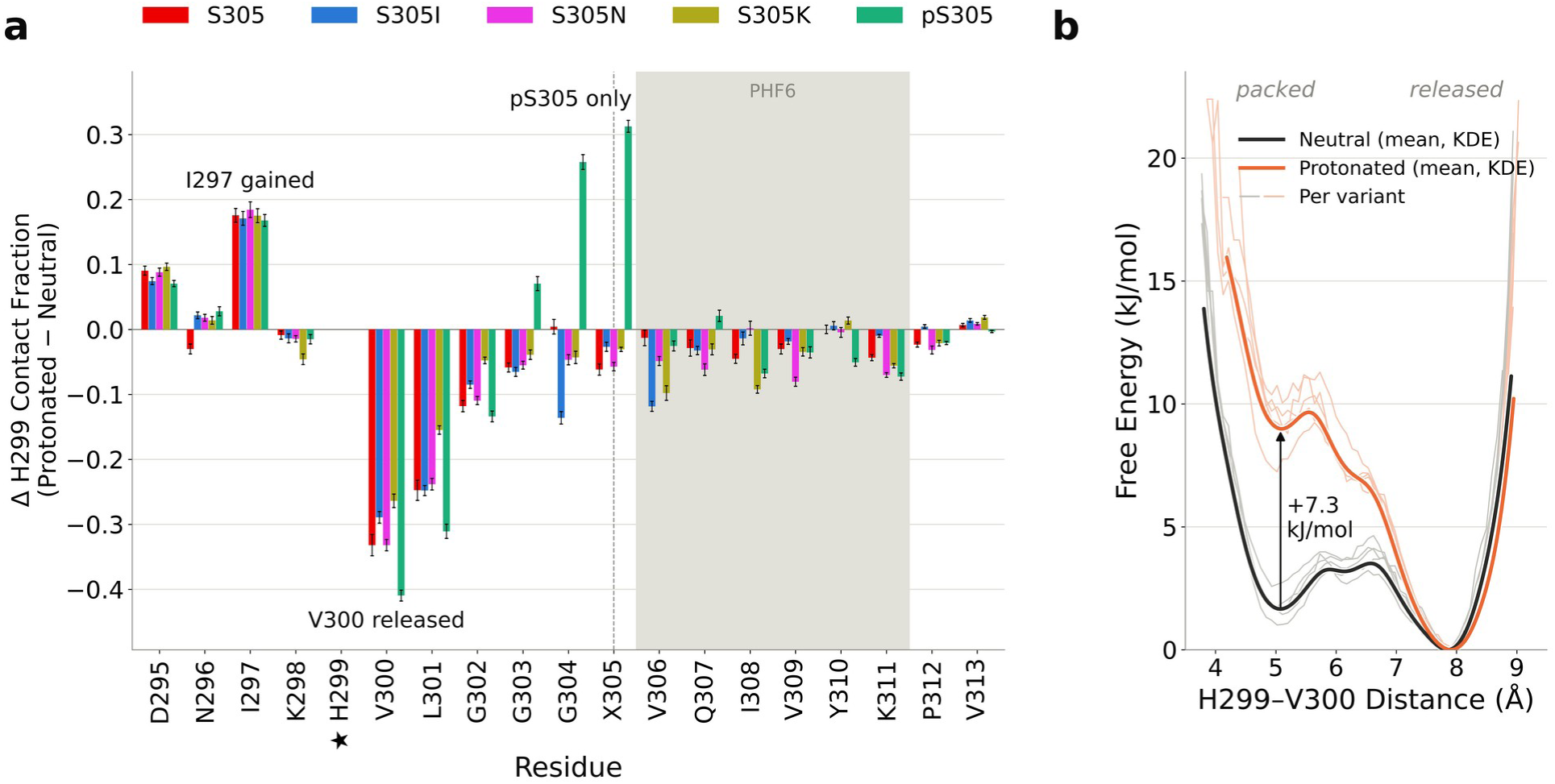
Monomer ensembles at 300 K of jR2R3-P301L with wild-type S305 and four 305 variants (S305I, S305N, S305K, and phosphoserine pS305), each with H299 modelled as neutral (HIE) or protonated (HIP). a, Difference in side-chain contact fraction between H299 and every other residue, (protonated – neutral). Neutral H299 contacts V300, whereas protonated H299 contacts I297. In pS305, protonation also produces a dominant H299–pS305 contact. **b,** One-dimensional free-energy profiles along the H299–V300 side-chain center-of-mass distance. Light curves show raw individual systems and bold curves show the KDE-smoothed average for each protonation state. All ten systems share a global minimum at ∼8.0 Å (the released state). The packed state lies 2–4 kJ mol^−1^ above this minimum when H299 is neutral and 8–12 kJ mol^−1^ above it when H299 is protonated. These offsets correspond to packed-state occupancies of 17–31% and 1–4%, respectively. A two-dimensional landscape over PHF6 facial preference and proximity is shown in **Extended Data Fig. 8**.

**Fig. 5.**
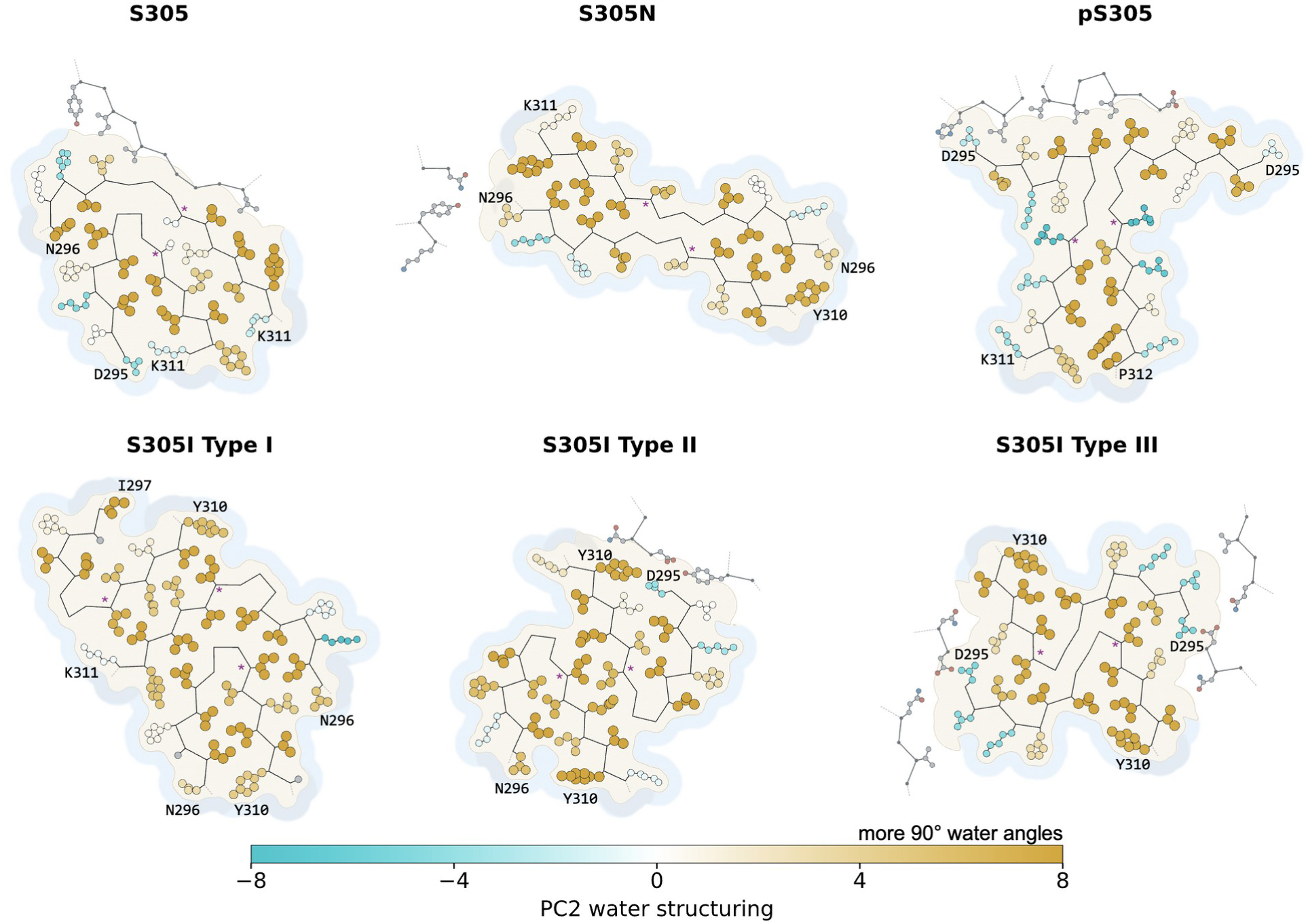
Water structure reveals hydrophobic interfaces in S305 amyloid fibrils. Side chains are colored by local water structuring as described by second principal component variations in its angular correlations (PC2), which are a mechanism associated with interfacial hydrophobicity. Positive values (gold) indicate side chains with more unstructured water (enriched in less structured ∼90° angles) associated with a lower desolvation penalty, whereas negative values (cyan) are associated with side chain hydrophilicity and a higher desolvation penalty. Blue and beige shading denote solvent-exposed and buried surfaces, and the surrounding chemical context around the protofilament is shown. Purple asterisks denote site 305.

A side-chain contact map reports which residues pack against one another, not the backbone conformation, so we read this as a local reorganization of intramolecular contacts and not as a change in secondary structure. The rearrangement centers on a residue of established mechanistic significance. Longhini et al. showed that a protective β-hairpin folds PHF6 back against the R2 strand, held closed by two cross-loop contacts, the V300–S305 pinch and the K298–Q307 clamp; both must release before PHF6 can stack, and P301L lowers the barrier to opening each.^19^ Han et al. placed the first templated docking contact at a specific contact region (CR1) near the water-pinning hotspot centered on V300, where the local hydrophobicity raised by P301L makes release of the low-entropy hydration shell favorable and so facilitates docking and β-sheet formation.^19,24^ V300 is therefore shared by three elements: the pinch, the P301L-sensitized dewetting site and the CR1 dock, and is the contact H299 releases on protonation, letting go of one end of the pinch that clasps the hairpin shut. This makes H299 a protonation-gated latch: the release is the same in all five variants and biases the monomer toward the open state rather than selecting a fold.

The pinch has two ends, with one variable at each: residue 305 is the C-terminal residue (X) of the LGGGX motif that forms the loop of the strand–loop–strand and anchors the V300–S305 pinch, while H299 flanks it from the N-terminal side. The closure is the backbone folding the loop back, not a V300–305 side-chain bond, so neither the 305 side chain nor H299 touches the other; they are coupled only because both act on the same turn. The ThT series reports that coupling, since the same protonation event has different consequences depending on the side chain at 305 (**Fig. 1f**).

One-dimensional free-energy profiles along the H299–V300 side-chain center-of-mass distance (**Fig. 4b**) place the global minimum of both protonation states at ∼8.0 Å, the released state in which H299 contacts I297. Across the five variants, the packed state, with H299 contacting V300, lies 2–4 kJ mol⁻¹ above this minimum when H299 is neutral and 8–12 kJ mol⁻¹ above it when protonated, so V300 is free in 69–83 % of the neutral ensemble and in 96–99 % of the protonated one. Protonation therefore does not create the open state but shifts towards an opening the neutral ensemble already favors. This H299 pH response has the same local effect in every variant and so cannot by itself account for their differing aggregation behavior.

We examined an additional reaction coordinate tracking the position of PHF6 relative to R2, but we do not find a variant-specific bias. (**Supplementary Note 3, Extended Data Fig. 8**). We therefore interpret the PHF6 orientation differences (**Fig. 2** and **3**) as arising during nucleation and higher-order assembly, and hence turn to the interfaces that hold each variant’s fibril together.

### Hydrophobicity of the protofilament interfaces

To gain insight on what holds together the amyloid filaments, we characterized the hydrophobicity of lateral interfaces in each protofilament. We analysed water structuring at solvent-facing and internal interfaces in protofilaments by performing explicit solvent molecular dynamics simulations and measuring water structural order through its three-body correlations (the water 3-body angle distribution. ^25^ This metric shows that near hydrophobic moieties, increased tetrahedral water (∼109°) angles can indicate low-entropy waters that are prone to being released, while increased ∼90° water angles are associated with unstructured water that is also prone to desolvation; these types of water structural shifts can be succinctly described by measuring the principal components corresponding to shifts in the water 3-body angle distribution. ^26^ We previously reported the second principal component of the 3-body angle distribution (PC2), is correlated with surfaces that desolvate early in fibril formation. ^24,27^

Across all the protofilaments, the simulations suggest that the VIY interface is the dominantly hydrophobic surface. It forms hydrophobic contacts with a variety of other hydrophobic surfaces: with I297 and V300 in S305, S305N, and S305I Types I-II; with L301 in S305 and S305I Types I and III; and with a second VIY interface in pS305. In the S305I variants, I305 is highly hydrophobic and buried. S305I variants are largely held together by hydrophobic interactions, while pS305 has more salt bridges and interacts with hydrophilic surfaces that are solvated. In S305 a second protofilament attaches to the one shown by burying an extended hydrophobic interface consisting of VIY and L301; in pS305 the second protofilament attaches to the one shown by burying an extended hydrophobic interface while forming a salt bridge with D295′. In both S305N and S305I Type II a second protofilament attaches to the one shown by burying a hydrophobic Y310 while forming a salt bridge with D295. Hydrophobic burial of VIY is therefore the common force holding the inter-chain and inter-protofilament interfaces together; because the interface is comparably hydrophobic in each variant, hydrophobicity does not by itself distinguish the folds, and the orientation of the VIY face sets where that interface forms and then locks it into the fibril (Supplementary Note 4).

### Seeding selectivity *in vitro* and in cells

In templated seeding a preformed fibril recruits soluble monomer and imposes its fold on it. Because the monomer ensembles show no variant-specific conformational bias (Extended Data Fig. 8), the recruited fold is not preprogrammed in solution, so any seed–monomer selectivity must be set by the chemistry the monomer presents at the templating interface. We therefore asked whether the structurally distinct S305 fibrils differ in which soluble monomers they recruit. *In vitro,* all four fibril preparations seeded aggregation of freshly dissolved monomer, demonstrating that each architecture is competent for templated assembly (**Fig. 6a, b and Extended Data Fig. 9 and 10**). S305I fibrils preferentially recruited S305I monomer, whereas S305N fibrils favored S305N and pS305 fibrils most strongly recruited pS305, with substantial cross-seeding of S305N. In contrast, the parent S305 fibril was comparatively permissive, efficiently recruiting several variant monomers. However, the magnitude of seeding depended strongly on the combination of seed and monomer, revealing distinct self- and cross-seeding compatibility profiles rather than uniform templating behavior.

**Fig. 6.**
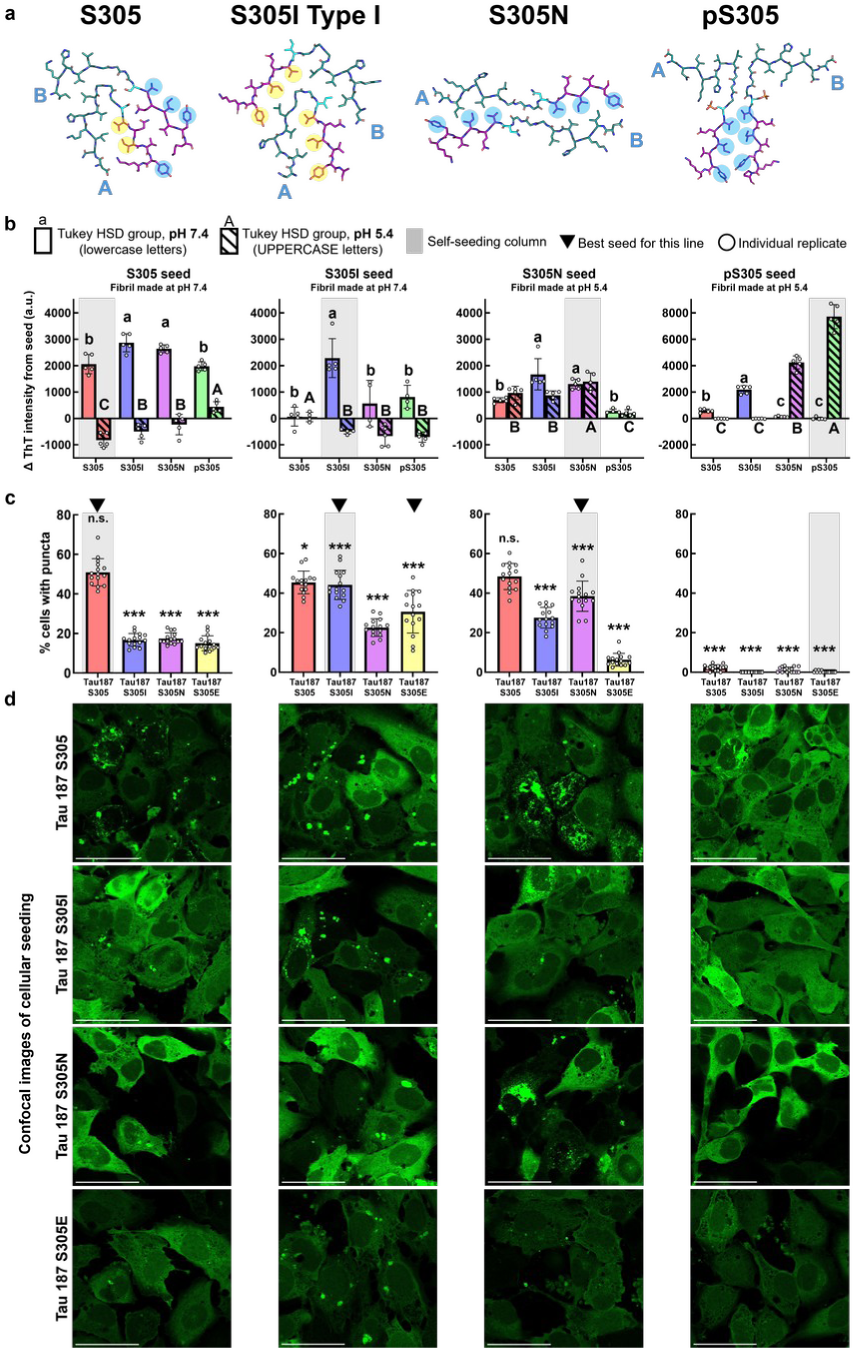
**S305-dependent fibrils display distinct self- and cross-seeding compatibility profiles**. **a,** Cross-sectional views of the S305, S305I, S305N and pS305 fibril folds, with the PHF6 hydrophobic residues (V306, I308, Y310) marked in yellow (inward) and blue (outward) with the orientations according to in Figure1. **b,** *In vitro* cross-seeding matrix. Fibril seeds generated from S305, S305I, S305N and pS305 were added at equal mass to freshly dissolved S305, S305I, S305N or pS305 monomer at pH 7.4 or pH 5.4. Seeding is reported as Δ, the mean ThT amplitude over the 14–16 h window minus the mean of the seed-only wells run on the same plate at the same pH (mean with 95% confidence interval; n = 4–5 wells). At each seed’s optimal pH, Δ toward S305, S305I, S305N and pS305 monomer, respectively, was: S305 seed (7.4) +2,053, +2,868, +2,612, +1,964; S305I seed (7.4) +83, +2,264, +565, +845; S305N seed (5.4) +979, +896, +1,426, +234; pS305 seed (5.4) −14, −13, +4,251, +7,719 a.u. (full values and 95% CIs in Supplementary Table 2). Letters are the compact display of a Tukey HSD test across the four monomers within a panel, bars sharing a letter not differing at p = 0.05. **c,** Cellular cross-seeding in H4 cells expressing mClover3-Tau187-P301L reporters (S305, S305I, S305N or the S305E phosphomimic) were transduced with sonicated fibrils of each variant values give the percentage of puncta-positive cells (mean ± s.d.; n = 15 fields). Each seed was most active in its matching reporter (S305I seed in S305I cells, 44 ± 7%; S305N seed in S305N cells, 38 ± 8%), the S305 reporter was seeded productively by all (S305, S305I, S305N seeds: 51 ± 7%, 45 ± 6%, 48 ± 7%), and pS305 seeds produced essentially no puncta in any line (0–2%). **d,** Representative confocal images of each cell line following fibril treatment. S305I-seeded puncta were circular and blob-like, distinct from the elongated, strand-like inclusions produced by S305 and S305N seeds. Scale bar, 50 µm.

Each seed was tested at the pH at which its fibrils were formed, which is also the pH at which it self-seeds most efficiently (**Fig. 6b**). S305 and S305I seeds were tested at pH 7.4, and S305N and pS305 seeds at pH 5.4. Each of the three substituted fibrils recruited its own monomer best. Its own monomer beats the mean of the other three monomers by 1,767 a.u. for S305I, 723 a.u. for S305N and 6,311 a.u. for pS305 (all p ≤ 0.006; Supplementary Note 5). The parent S305 fibril did the opposite. It recruited its own monomer only third best and did better with S305I and S305N monomer (its own monomer fell 428 a.u. short of the mean of the alternatives, p = 0.046). pS305 ranks S305N second after itself (+4,251), the one other fold whose VIY face turns away from R2. Because the first templated contact is proposed to form around sites 300–301,^24^ which VIY face the incoming monomer presents there is what a seed can select on (Supplementary Note 6). Thus, chemical variation at residue 305 alters not only fibril architecture but also the range of monomers that can be productively recruited by the resulting assemblies.

To test whether these preferences hold in cells, we made H4 neuroglioma reporter lines expressing mClover3-Tau187-P301L that differ only at residue 305 (S305, S305I, S305N or S305E), and challenged them with S305, S305I, S305N or pS305 fibrils. In the S305I and S305N reporters, the matching seed was the most active (S305I seed in S305I cells, 44 ± 7%; S305N seed in S305N cells, 38 ± 8%; Fig. 6c), well ahead of the next-best seeds (28% and 23%, respectively). The S305 reporter was less selective and was seeded productively by S305, S305I and S305N fibrils alike (51 ± 7%, 45 ± 6% and 48 ± 7%). pS305 fibrils produced almost no puncta in any line (0–2%), despite seeding robustly in vitro, but because they template efficiently in vitro, this reflects the cellular context, since pS305 requires acidic conditions to assemble (Fig. 1f), which the near-neutral cytosol does not provide. The full matrix, with raw traces, per-condition controls and statistics, is in Supplementary Note 5, Supplementary Tables 2–4 and Extended Data Figs. 9 and 10. Together, the in vitro and cellular data indicate that S305-dependent fibril architectures encode distinct but overlapping seeding compatibilities.

## Discussion

By combining designed peptide variants with cryo-EM, seeding assays and REMD, we identify S305 as a chemically sensitive position that sets the structural environment around PHF6. The remodelling sets the orientation of the PHF6 hydrophobic (VIY) face relative to R2, a feature that also distinguishes the patient-derived 4R folds. Each substituted variant fibril preferentially recruits its own identical monomer. H299 protonation acts distinctly by setting how readily assembly proceeds rather than determining which fold is adopted. That one proton and one side chain, six residues apart across the same turn, each redirect the outcome argues that aggregation propensity is set by a small number of local interactions across the R2/R3 junction. The axial hydrogen-bonding network provides a robust amyloid scaffold, whereas the lateral side-chain packing of PHF6 remains chemically adaptable. PHF6 therefore behaves as a structurally adaptable module rather than a rigid aggregation element: V306, I308 and Y310 are conserved, yet across these structures they adopt different backbone conformations, side-chain orientations and protofilament interfaces while the sequence stays the same.

Few residues integrate as many biologically relevant perturbations as S305: disease mutations, exon 10 splicing, phosphorylation and isoform-specific variation all converge there. The importance of the flanking sequence is supported by the essential role of K311 in fibril formation,^28^ and by the homologous region of MAP2, which carries glutamine at the position equivalent to 305 and forms non-amyloid aggregates rather than tau-like filaments.^29^ Lysine at 305 blocks assembly from both sides (Supplementary Note 7). A minimal peptide was therefore a requirement to selectively investigate the effect of the 305-side chain chemistry: in human neurons all three S305 codon variants, the synonymous one included,^13,14^ raise 4R tau by increasing exon 10 inclusion,^30^ and a substitution here is never only a change in side-chain chemistry. The 19-residue peptide has no exon 10 and no isoform ratio, so the side chain is the only variable across the panel.

Despite its short length the peptide reproduces key architectural features of disease-derived fibrils: one S305I polymorph matches the brain-derived MAPT S305I and LNT folds, and S305N reproduces the Pick fold locally while differing from it globally (APD = 67%). The correspondence is partial in both senses: that polymorph is the least populated of four (7.3%), and the jR2R3 segment superposes to 0.6-0.7 Å while the surrounding protofilament organization does not. We read the two together as one result: the R2/R3 junction carries enough chemical information to specify the disease-fold conformation but not enough to select it. In vitro the peptide samples several folds and the disease-like one is a minority species, whereas in the brain that conformation is the one that propagates, suggesting that selection is imposed by the cellular environment and by serial templating. Self-complementary strands (Supplementary Note 8) likely substitute for contacts normally provided by the neighbouring repeats, which require sequence beyond R2/R3. No patient-derived S305N fibril structure exists, so whether the human mutation favours a similarly extended R2/R3 organization in full-length tau remains open. The S305 reporter line carries serine at 305 on a P301L background, so its permissiveness is a statement about the chemistry at 305; with that qualification it suggests that in heterozygous MAPT S305I carriers, S305I fibrils could recruit tau translated from the serine allele.

The jR2R3 system captures only part of the structural and chemical landscape available to full-length 4R tau. In particular, the peptide lacks PHF6* (275VQIINK280), the 4R-specific amyloidogenic segment within R2, as well as interactions and post-translational modifications involving the surrounding repeat domains. Acetylation of K280 within PHF6*, for example, can strongly promote fibrillization and may alter both nucleation and lateral packing in ways not represented here. The use of P301L, heparin and defined solution conditions also means that the relative populations of the peptide polymorphs need not reproduce those formed by full-length tau in cells or human brain. These limitations are also the main advantage of the system: local chemistry can be manipulated independently while the surrounding sequence is held constant. Our findings therefore provide a framework in which disease-associated mutations and phosphorylation reshape, rather than uniquely determine, the tau fibril landscape.

The pH-dependent aggregation of pS305, together with the pH-dependent fibril quality of S305N, establishes H299 as an electrostatic regulator of assembly, consistent with the K298–H299–pS305 interaction seen in the cryo-EM structures. H299 titrates across the pH range tau encounters, and its effective pKa depends on its environment because the microtubule surface’s negative potential is estimated to upshift the imidazole pKa from 6.3 to about 7.0.^21^ Because nucleation is limited by a minor, assembly-competent population, modest acidification of the kind reached in inflamed tissue or in endolysosomal compartments can shift the outcome without protonating the majority. For the phosphorylated proteoform acidification converts an aggregation-resistant species into an aggregation-competent one; for the N305 proteoform it does something different and, for propagation, equivalent, since S305N aggregates at either pH but only the acidic condition yields ordered fibrils that seed. S305E, constitutively charged, inhibits assembly outright, so the phosphomimic does not reproduce the conditional, pH-gated competence of phosphoserine, and a negative result with S305E does not license a conclusion about phosphorylation at 305. Local pH may therefore act as a proteoform-selective modulator of tau strain formation.

## Acknowledgements

We thank the advanced cryo-EM suite at the Van Andel Research Institute and the cryo-EM core facility. We are grateful to X. Meng, G. Zhao and I. Ratnayake for their assistance with cryo-EM data acquisition, and the Van Andel Institute high-performance computing team for their support. This work made use of the BioCryo facility (RRID:SCR_021288) of Northwestern University’s NUANCE Center, which has received support from the IIN and Northwestern’s MRSEC program (NSF DMR-2308691).

## Funding

It was supported by the Van Andel Institute and a West Mich-igan Neurodegenerative Diseases Program Pilot Award (MiP.022) to Y.Y.. Computational modeling was supported by NSF-ANR MCB/PHY 2423885. Simulations were performed using resources of the Extreme Science and Engineering Discovery Environment, which is supported by the NSF grant ACI-1548562 (project TG MCA05S027 using the Purdue Anvil Cluster) from the Advanced Cyberinfrastructure Coordination Ecosystem: Services & Support (ACCESS) program, which is supported by U.S. National Science Foundation grants #2138259, #2138286, #2138307, #2137603, and #2138296 and the computational facilities purchased with funds from the National Science Foundation (CNS-1725797) and administered by the Center for Scientific Computing (CSC). The CSC is supported by the California NanoSystems Institute and the Materials Research Science and Engineering Center (NSF DMR 2308708) at UC Santa Barbara. S.L. and J.-E.S. acknowledge the generous donation of an anonymous donor, and JES acknowledges support from the NIH MIRA under grant R35GM163771. This work was supported by the National Institutes of Health (R35GM136411 to S.H., NIH NIA Grant to S.H. and K.S.K.) and the Rainwater Foundation.

## Author Contributions

A.J.D. designed the peptide constructs and the overall study, prepared peptide samples, performed the ThT aggregation and in vitro seeding assays and negative-stain TEM, analyzed the in vitro and structural data, and wrote the manuscript.

H.Z. prepared cryo-EM grids, collected and processed the cryo-EM data, built and refined the atomic models, performed structural analyses and comparisons, prepared the structural figures, and contributed to writing and revising the manuscript.

K.E. contributed to cryo-EM sample preparation and data collection on pS305, and performed structural analyses and comparisons.

J.S. performed monomer REMD simulations and analyzed the resulting data.

M.S.S. and J.E.S. supervised the molecular dynamics and REMD simulations and contributed to their analysis.

S.L., performed the hydrophobicity mapping and molecular dynamics simulations and analyzed the resulting data.

A.P.L., performed the in-cell seeding experiments and confocal microscopy imaging, and analyzed the cell-seeding data.

V.V., D.Q. and H.W. contributed to peptide synthesis, sample preparation, and seeding experiments.

K.S.K. conceived the study, supervised the cell-based seeding experiments, and contributed to manuscript writing.

S.H. conceived and supervised the study, acquired funding, and edited the manuscript.

Y.Y. supervised the cryo-EM structure determination, analyzed the structural data, supervised structural comparisons and figure preparation, and wrote and revised the manuscript.

All authors reviewed and approved the final manuscript.

## Competing Interests

A.J.D. and S.H. are co-founders of TauSeeK LLC, a company developing synthetic tau fibril design tools for tauopathy drug discovery and diagnostics; A.J.D. serves as Chief Scientific Officer and S.H. as Chief Executive Officer. A.J.D., S.H., V.V., A.P.L., S.L. and K.S.K. are inventors on a pending patent application, “Disease-Specific Fibrils and Uses Thereof” (applicants: Northwestern University and The Regents of the University of California; U.S. provisional applications 63/683,057 and 63/701,989), covering the synthetic disease-specific tau fibrils and their uses described in this work. The remaining authors declare no competing interests.

## Data Availability

Cryo-EM maps were deposited to the EM Data Bank under accession codes EMD-76778 for S305I type1, EMD-76780 for S305I type2, EMD-76782 for S305I type3, EMD-76785 for pS305 type1, EMD-76786 for pS305 type2, EMD-76787 for pS305 type3, and EMD-76783 for S305N type1. Corresponding refined atomic models were deposited to the PDB under accession codes 12VG for S305I type1, 12VI for S305I type2, 12VK for S305I type3, 12VN for pS305 type1, 12VO for pS305 type2, 12VP for pS305 type3, and 12VL for S305N type1. Please address requests for materials to K.S.K., S.H., Y.Y.

## Code Availability

Custom analysis code is written in Python 3 (NumPy, SciPy, Matplotlib and MDAnalysis). The hydrophobicity-mapping code is openly available at https://github.com/samlobo/HydroMap. The remaining custom scripts (replica-exchange molecular dynamics analysis, including residue-residue contact fractions and free-energy landscapes, and the in vitro and cell seeding statistics) will be made available to editors and reviewers on request during peer review and deposited in a public repository with a citable DOI (Zenodo) on acceptance. Molecular dynamics trajectories are available from the authors on reasonable request.

## Methods

### Peptide synthesis

jR2R3-P301L variants spanning residues 295–313 of 2N4R human tau (S305, S305I, S305N, S305K, S305E, and phosphorylated pS305) were synthesized by Fmoc solid-phase peptide synthesis (GenScript; >95% purity by HPLC). Identity was confirmed by LC-MS. Lyophilized peptides were reconstituted as 1 mM stocks in ultrapure water and stored at −20 °C until use.

### ThT fluorescence assay

Peptides were diluted to 25 µM in PBS at pH 8.4, 7.4, 6.4, 5.4 or 4.4 with 20 µM ThT and 6.25 µM heparin (Alfa Aesar), in a total volume of 30 µL per well. Aggregation was monitored in 384-well plates at 37 °C under stationary (non-shaking) conditions using a Tecan Spark plate reader (bottom-reading fluorescence mode; excitation 430 nm [35 nm bandwidth], emission 485 nm [20 nm bandwidth]), with readings every 4 min for 20 h. Each condition was run in *n* = 5 replicate wells (*n* = 4 for a small number of conditions, noted in the source data). Aggregation curves are reported as mean ± SD.

### Negative-stain TEM

Fibrils were collected at 24 h from both pH conditions for every variant. 200-mesh Formvar/carbon-coated copper grids (Electron Microscopy Sciences, FCF-200-Cu) were glow-discharged for 45 s (PELCO easiGlow). 5 µL of sample was applied to the grid for 1 min and blotted with Whatman filter paper; 5 µL of ultrapure water was then applied and immediately blotted; 5 µL of 2% uranyl acetate was then applied for 1 min before blotting to dryness. Grids were imaged on a JEOL JEM-1400 TEM operating at 120 kV with a Gatan OneView 4k × 4k CMOS camera, at the magnifications given in the figure legends. Scale bars, 200 nm.

### Cryo-EM sample preparation and data collection

Quantifoil R1.2/1.3 300 mesh Cu holey carbon grids were glow-discharged for 30 s using a glow-discharge cleaning system (Solarus II Plasma Cleaner, Gatan, Inc). 3 µL sample was applied on the grids in the chamber of Vitrobot Mark IV (FEI; 95% humidity; 8 °C), blotted for 5 s with blot force 2, and vitrified by plunging it into liquid ethane. Cryo-EM data were collected using SerialEM in the super-resolution mode on a 300 kV Titan Krios (FEI) equipped with a Gatan K3 Summit direct electron detector (pixel size 0.828 Å /pixel), using a BioQuantum energy filter with a slit width of 20 eV. Images were recorded using the counting mode (exposure, 2.98 s per 50-frame movie; dose rate, 20.0 electrons/pixel/s; defocus, 1.2 to 1.8 µm).

### Helical reconstruction

Frames of individual movies were aligned using MotionCor2,^31^ and contrast transfer-function estimations were performed using CTFFIND4.^32^ Image processing was performed with RELION 5.1,^33^ including particles extraction, 2D classification, 3D classification, 3D auto-refinement, and post-processing. For all datasets, initial 3D reference models were generated *de novo* from selected 2D class averages. For the helical rise, 4.75 Å was used as the initial value, and helical twist according to the observed cross-over distances of the filaments in the micrographs.

2D classification of 900-pixel box size (bin 3) was used to calculate the initial crossover distance. Particles were extracted into 256-pixel box size for further processing. 3D auto-refinement and 3D classification were applied to select the best segments for each structure. Bayesian polishing and CTF refinement were performed to further improve map resolution.^34^ Final reconstructions were sharpened using standard RELION post-processing programs, and global resolutions were estimated from Fourier shell correlation (FSC) at the 0.143 criterion between independently refined half-maps, with phase randomization applied to correct for convolution effects introduced by a generous, soft-edged solvent mask.^35^ Helical symmetry was imposed on the post-processed maps using the relion_helix_toolbox program, and the resulting maps were used for model building and refinement. For further details, see **Supplementary Table 1** and **Extended Data Fig. 4**.

### Model building and refinement

The ModelAngelo-predicted structure models were used as the start model for model building.^36^ Iterative cycles of model building in Coot 0.9.8.96,^37^ and refinement in Servalcat were subsequently performed.^38^ All density map-related figures were prepared in ChimeraX 1.10. Additional information can be found in **Supplementary Table 1**.

### Hydrophobicity mapping and molecular dynamics simulations

Replica-exchange molecular dynamics (REMD) simulations were performed with GROMACS 2021.2,^39^ using the AMBER99SB-DISP force field and its associated modified TIP4P-D water model,^40,41^ with phosphoserine modelled in the −2 charge state.^42^ Ten systems were prepared: monomeric jR2R3-P301L with wild-type Ser305 and with S305I, S305N, S305K and pS305, each with His299 modelled neutral (ε tautomer) or protonated. Each monomer was built in a random-coil conformation in ChimeraX 1.6.1,^43^ centered in an 8.0 nm dodecahedral box, solvated with approximately 12,000 water molecules and neutralized with Na+ or Cl− counterions. Systems were energy-minimized by steepest descent to a maximum force below 1,000 kJ mol^−1^ nm^−1^, then equilibrated for 5 ns in the NPT ensemble at 300 K and 1 bar using the Berendsen thermostat (0.5 ps relaxation time) and Berendsen barostat (3 ps relaxation time),^44^ 10 ns NPT with the velocity-rescale thermostat (0.5 ps relaxation time) and Parrinello–Rahman barostat (2 ps relaxation time),^45,46^ and 5 ns NVT with the Nosé–Hoover thermostat (3 ps relaxation time) and Parrinello-Rahman barostat (2 ps relaxation time),^47,48^ with the isothermal compressibility fixed at 4.5 × 10^−5^ bar^−1^. Production REMD was run in the NVT ensemble with 64 replicas spanning 292.7–455.6 K, chosen to maintain 20–30% exchange probabilities, with exchanges attempted every 3 ps. Trajectories spanned 400 ns per replica with analysis confined to the final 200 ns of the 300 K ensemble. Dynamics used the leap-frog integrator with a 2 fs time step. Bonds involving hydrogen were constrained using the LINCS algorithm and water geometries were constrained using SETTLE.^49^ Nonbonded Lennard-Jones interactions were truncated at 1.2 nm, with long-range dispersion corrections applied for energy and pressure. Electrostatics were computed via the particle-mesh Ewald (PME) method with a 1.2 nm real-space cutoff and 0.12 nm grid spacing.^50^ Analyses used MDAnalysis 2.7.0,^51,52^ and GROMACS 2025.3.^39^ Residue-residue contact fractions were computed from side-chain heavy-atom center-of-mass distances with a 6.5 Å cutoff, using Cα for glycine, with uncertainties from a moving-block bootstrap of 1,000 replicates. One-dimensional free-energy profiles along the His299–Val300 side-chain distance were computed at 300 K in 60 evenly spaced bins referenced to the global minimum^27^.

### Fibril seed preparation

Fibril seeds were prepared from each aggregation-competent jR2R3-P301L variant (S305, S305I, S305N, pS305) under the pH condition yielding well-ordered fibrils in sufficient yield (pH 7.4 for S305 and S305I; pH 5.4 for S305N and pS305). S305K and S305E were excluded from seed preparation because neither aggregates under any condition tested.

After 24 h, fibril suspensions were purified by three successive wash-and-concentration cycles in PBS pH 7.4, followed by three cycles in ultrapure water (15 mL, 100 kDa MWCO centrifugal concentrator, Amicon Ultra; 4,000 rpm, 5 min per cycle) to remove unreacted monomer, heparin, and buffer salts. Purified fibrils were transferred to pre-weighed Eppendorf tubes and lyophilized, and dry mass was determined gravimetrically. Seeds were normalized by dry mass, using the molecular weight of the monomeric peptide as a proxy for fibril chain mass, then reconstituted in ultrapure water to 500 µM (monomer-equivalent) and fragmented by probe sonication (Qsonica, microtip; 30 s, 30% duty cycle) to generate a uniform short-fibril seed stock.

### In vitro seeding assay

Fibril seeds (25 µM monomer-equivalent, from the 500 µM stock described above) were added at equal mass ratios to freshly dissolved jR2R3-P301L monomer (25 µM; S305, S305I, S305N, or pS305) in PBS at the seed’s own aggregation-optimal pH (7.4 for S305 and S305I seeds; 5.4 for S305N and pS305 seeds), with 20 µM ThT. ThT fluorescence was monitored as described above. Seeding signal is reported as the mean fluorescence over a 14–16 h window (31 reads), background-subtracted against a matched seed-only control run on the same plate at the same pH. Each condition was run in *n* = 5 replicate wells (*n* = 4 for a small number of conditions, noted in the source data). Buffer-only and seed-only controls were included for every seed.

### Statistics

Seeding is reported as Δ = (mean amplitude of the seeded wells) − (mean amplitude of the seed-only wells of the same plate and pH), both taken over the 14–16 h window. SE(Δ) = √(s²seeded/nseeded + s²control/ncontrol), with degrees of freedom by the Welch–Satterthwaite approximation and 95% CI = Δ ± t(0.975, df) × SE(Δ). Monomers were compared within each seed × pH panel by one-way ANOVA followed by Tukey HSD (F = 9.0–272.8, with df from (3, 14) to (3, 16) according to the number of wells in each panel; exact P values in Supplementary Tables 2 and 3) and are reported as a compact letter display. Cell seeding was scored as the per-field proportion of puncta-positive cells, without normalization, and seeds were compared within each reporter line by one-way ANOVA (F = 73.9–253.9, p ≤ 1.8 × 10⁻¹⁹) followed by Tukey HSD. Wells within a plate are technical replicates. Analysis was performed in Python 3 with NumPy, SciPy and Matplotlib.

### H4 cell seeding assay

For seeding experiments, cells were plated in 96-well plates at 25,000 cells per well. The following day, tau fibrils were sonicated for 30 s at 30% power using a microprobe with 1-s on/1-s off pulses. Fibrils were diluted in Opti-MEM and incubated with 1.25 µL Lipofectamine 2000 per well for 15 min at room temperature before addition to cells at a final tau concentration of 1 µM. After 24 h, cells were fixed with 4% paraformaldehyde and imaged using a Leica SP8 confocal microscope.

Tau seeding was quantified by identifying cells containing one or more mClover3-positive puncta and normalizing the number of puncta-positive cells to the total number of cells analyzed. Three imaging fields were quantified per well, and experiments were performed across at least five independent cultures.

### Structural analysis of figures

Published cryo-EM structures of tau filaments were obtained from the RCSB Protein Data Bank (AD: PDB 5O3L; PiD: 6GX5; CBD: 6TJO; AGD: 7P6D; GGT: 7P66; PSP: 7P65; LNT: 7P6A; MAPT P301L: 9GG0; MAPT S305I: 10IJ; jR2R3-P301L: 8V1N). Cross-sectional views were generated in PyMOL (version 3.1.4.1) with the helical axis perpendicular to the viewing plane. For each PHF6 residue (V306–K311), side-chain projection direction was determined by computing the Cα→Cβ vector projected onto the fibril cross-section plane (perpendicular to the helical axis). The projected vector angle was measured relative to a reference axis defined by the mean Cα–Cα direction of the β-strand within each protofilament. Residues with a projected angle between 0° and 180° were assigned as rightward (R); residues between 180° and 360° were assigned as leftward (L).

## Extended Data Figures

**Extended Data Fig. 1.**
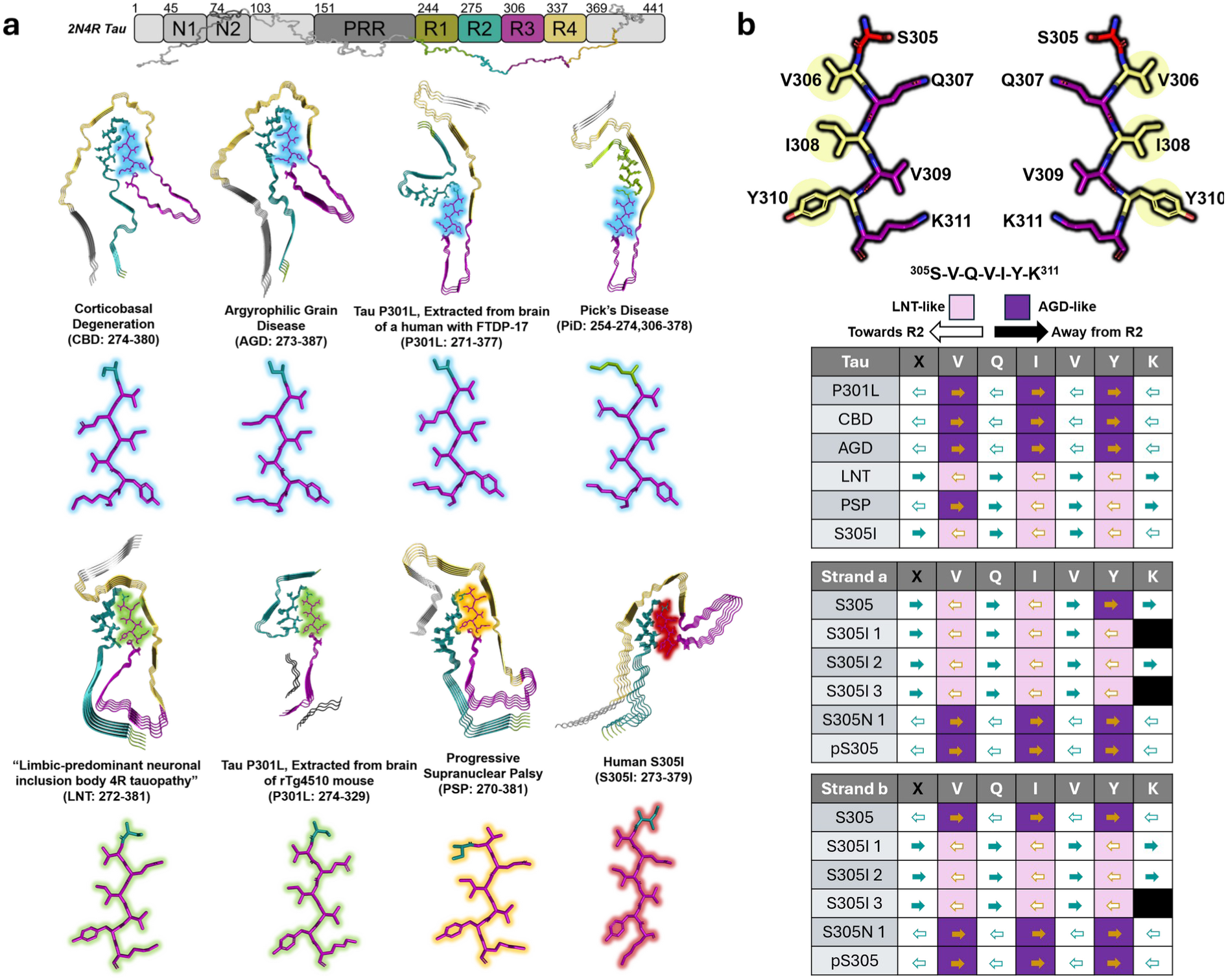
PHF6 side-chain orientations across tauopathy fibril cross-sections. **a**, Top rows: full protofilament cross-sections from published cryo-EM structures, with repeat domains color-coded (R1 green, R2 cyan, R3 magenta, R4 yellow/gold). Bottom rows: isolated PHF6 region (S/I305–K311) in cross-section showing residue-level side-chain projection directions. Note the unique PHF6 orientation of MAPT S305I (red), particularly the leftward K311 pointing toward an unresolved density. **b**, PHF6 assignments summarized in Table 1. Top: 305-311, Side: Disease, Left arrow: faces R2, Right arrow: faces away from R2. Table 2. Inner strand assignment of the folded peptide. Table 3. Complement strand assignment of the folded peptide.

**Extended Data Fig. 2.**
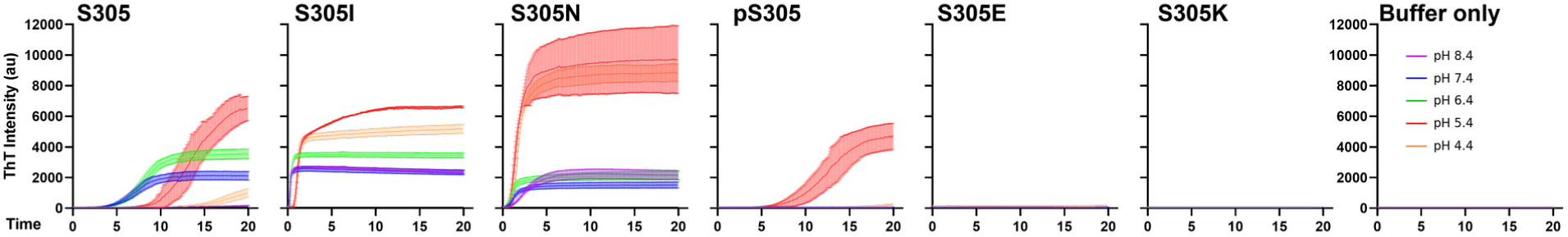
Heparin-induced ThT nucleation across the full pH range (8.4 to 4.4). Nucleation assay for all six peptides (S305, S305I, S305N, pS305, S305E, S305K) across five pH values (8.4 purple, 7.4 blue, 6.4 green, 5.4 red, 4.4 orange), each against a similar pH buffer-only reference (black). Traces are mean ± SD across heparin-replicate wells (n = 5, except S305I: n = 3 at pH 5.4 and n = 4 at pH 4.4, excluding the three wells missed during pipetting). The reader was stopped at 20.00 h, so every trace stops there rather than at a full plateau; S305 at pH 8.4 and pS305 at pH 4.4 had not clearly plateaued by the end and their onset/endpoint values are flagged accordingly in the accompanying source data. Baseline/endpoint/fold-change/onset/lag-time values underlying this figure are given in the accompanying source data.

**Extended Data Fig. 3.**
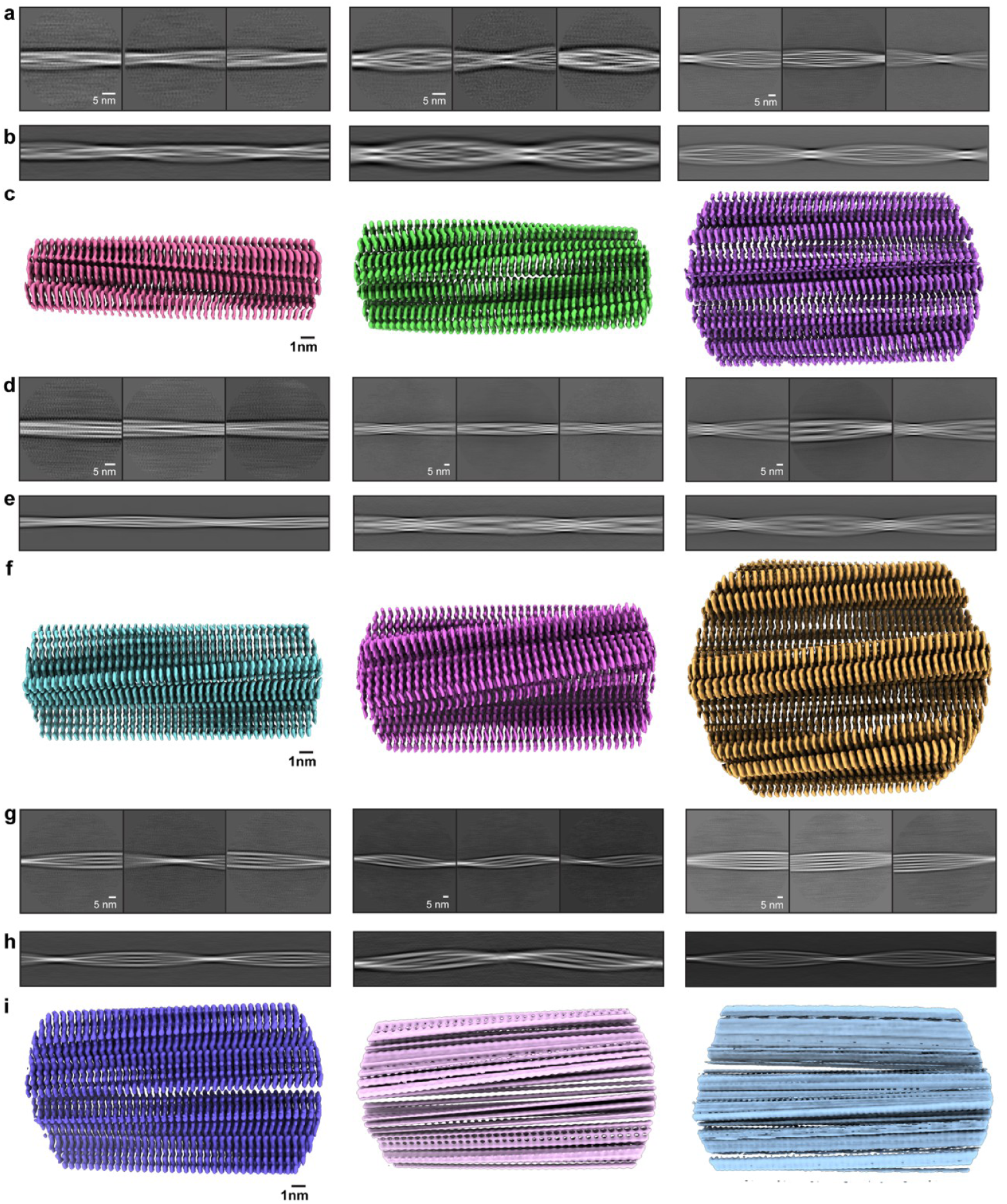
Cryo-EM of filaments from S305 variants. **a.** 2D class averages of three types of S305I filaments. **b.** Projection of initial models S305I for 3D reconstruction. **c.** Side views of the 3D reconstructions of S305I Type I (pink) Type II (green) and Type III (purple) showing separation of the β-strands. **(d)** 2D class averages of three types of pS305 filaments. **e.** Projection of initial models pS305 for 3D reconstruction. **f.** Side views of the 3D reconstructions of pS305 Type I (cyan) Type II (magenta) and Type III (orange) showing separation of the β-strands. **g.** 2D class averages of three types of S305N filaments. **h.** Projection of initial models S305N for 3D reconstruction. **i.** Side views of the 3D reconstructions of S305N Type I (purple) Type II (pink) and Type III (blue) showing separation of the β-strands.

**Extended Data Fig. 4.**
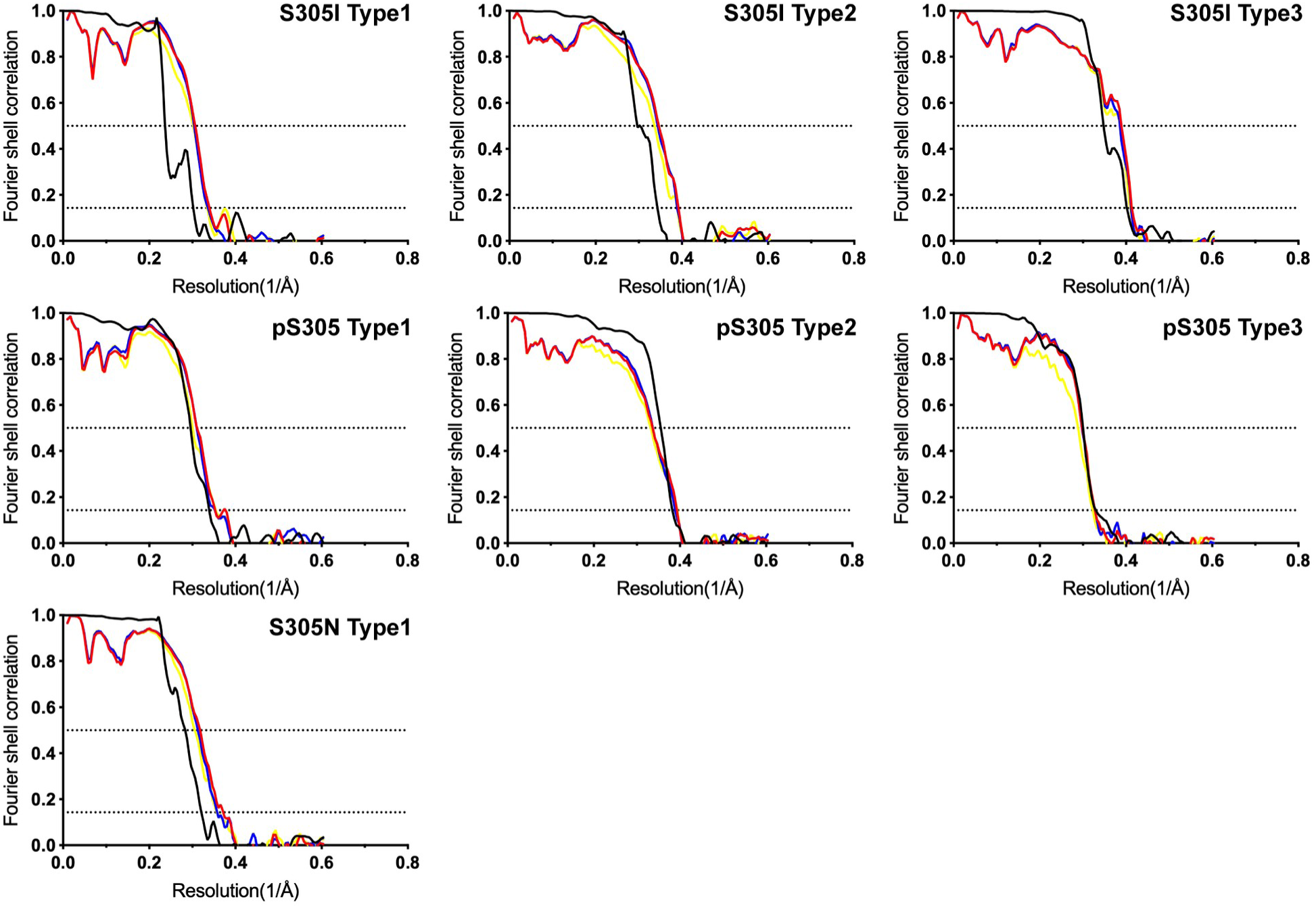
Evaluation of the resolution of cryo-EM maps and of refined models. Fourier shell correlation (FSC) curves between two independently refined half maps (black), between the refined atomic model and the cryo-EM re-construction (red), and between the two half maps (blue and yellow) of the singlet (top) and doublet (bottom).

**Extended Data Fig. 5.**
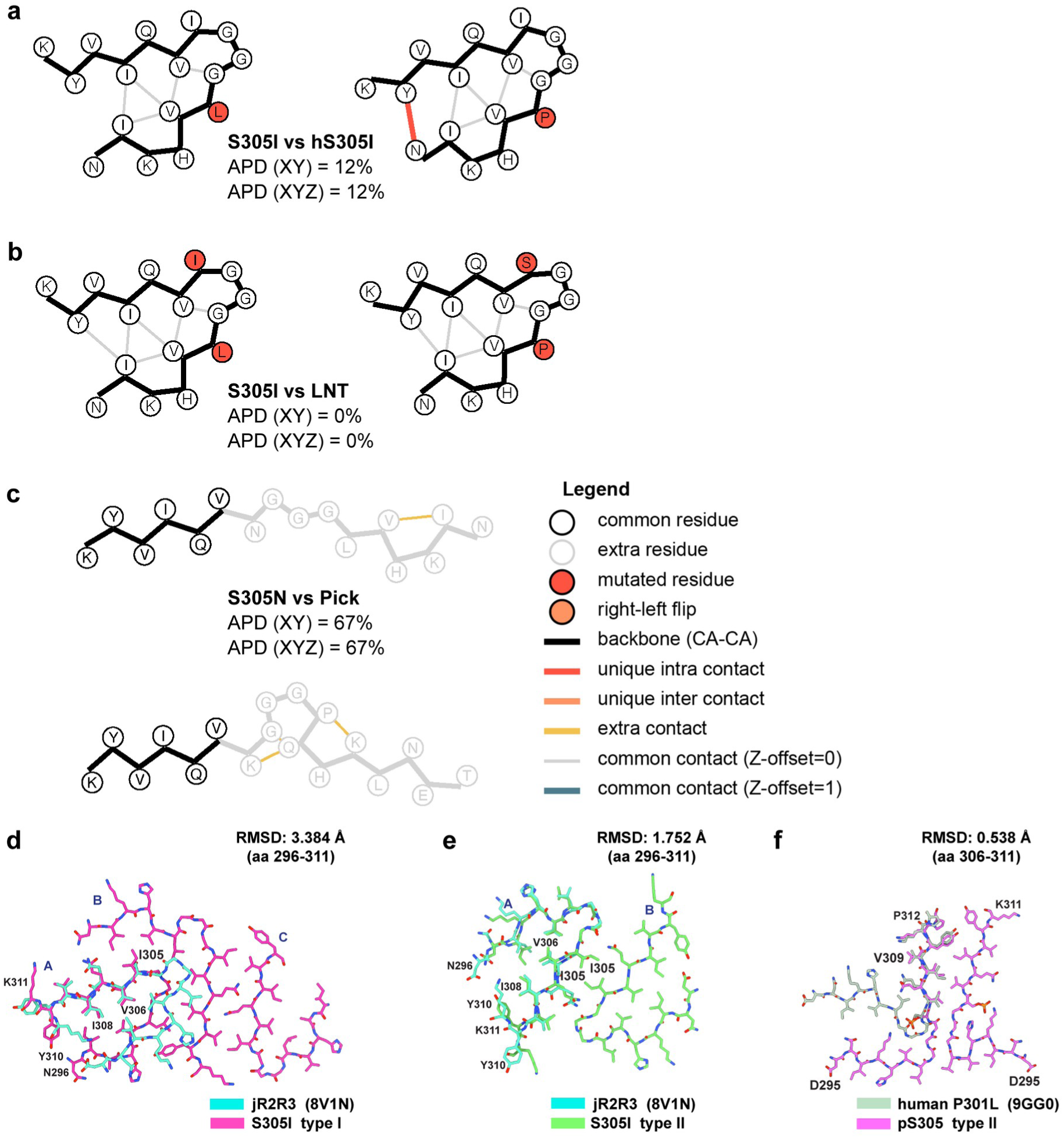
Amyloid packing differences and structural comparison of S305 variant fibrils with parent and brain-derived tau folds. Amyloid packing differences (APDs) are shown between S305I/N and the protofilament folds for human S305I (hS305I) **(a)**, LNT **(b)**, and Pick fold **(c). d,** Superposition of S305I Type I (magenta) with the previously determined parent jR2R3-P301L fibril (PDB 8V1N; cyan) over residues 296–311, giving an *r.m.s.d.* of 3.384 Å. **e**, Superposition of S305I Type II (green) with jR2R3-P301L (PDB 8V1N; cyan) over residues 296– 311, giving an *r.m.s.d.* of 1.752 Å. **f**, Superposition of pS305 Type II (magenta) with the brain-derived MAPT P301L filament (PDB 9GG0; pale green) over PHF6 residues 306–311, giving an *r.m.s.d.* of 0.538 Å. Selected residues are labelled to illustrate similarities and differences in local backbone trajectory and side-chain packing.

**Extended Data Fig. 6.**
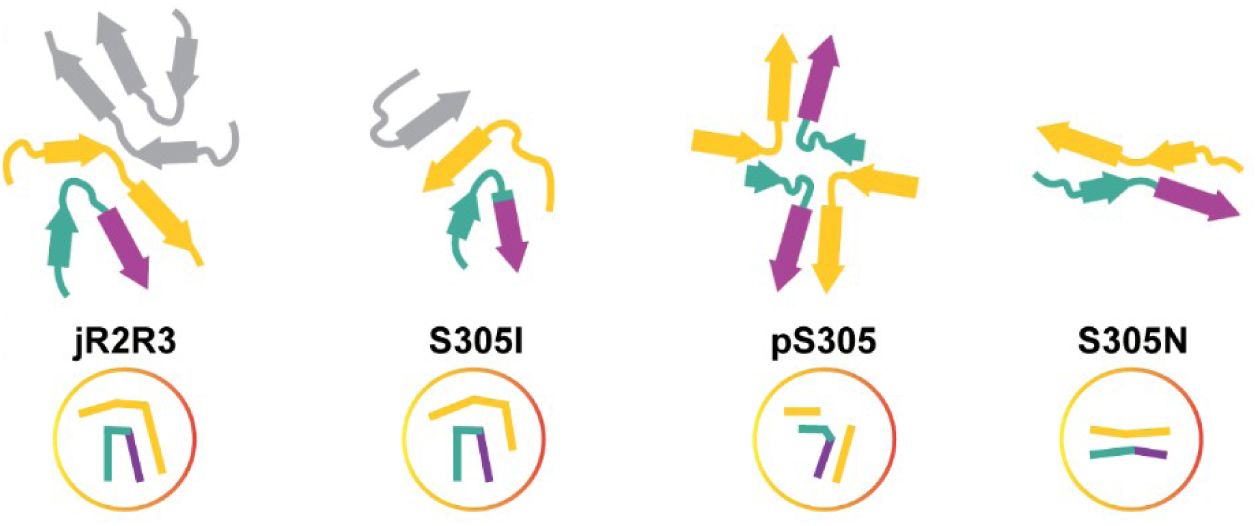
Self-complementary strands provide alternative packing elements in jR2R3 fibrils. Cross-sectional views of the previously determined jR2R3-P301L fibril and the S305I, pS305 and S305N peptide fibrils determined here. Simplified strand-topology representations of the corresponding peptide assemblies. Additional copies of the 19-residue peptide form complementary strands that occupy packing positions analogous to those supplied by more distant sequence segments in full-length tau fibrils.

**Extended Data Fig. 7.**
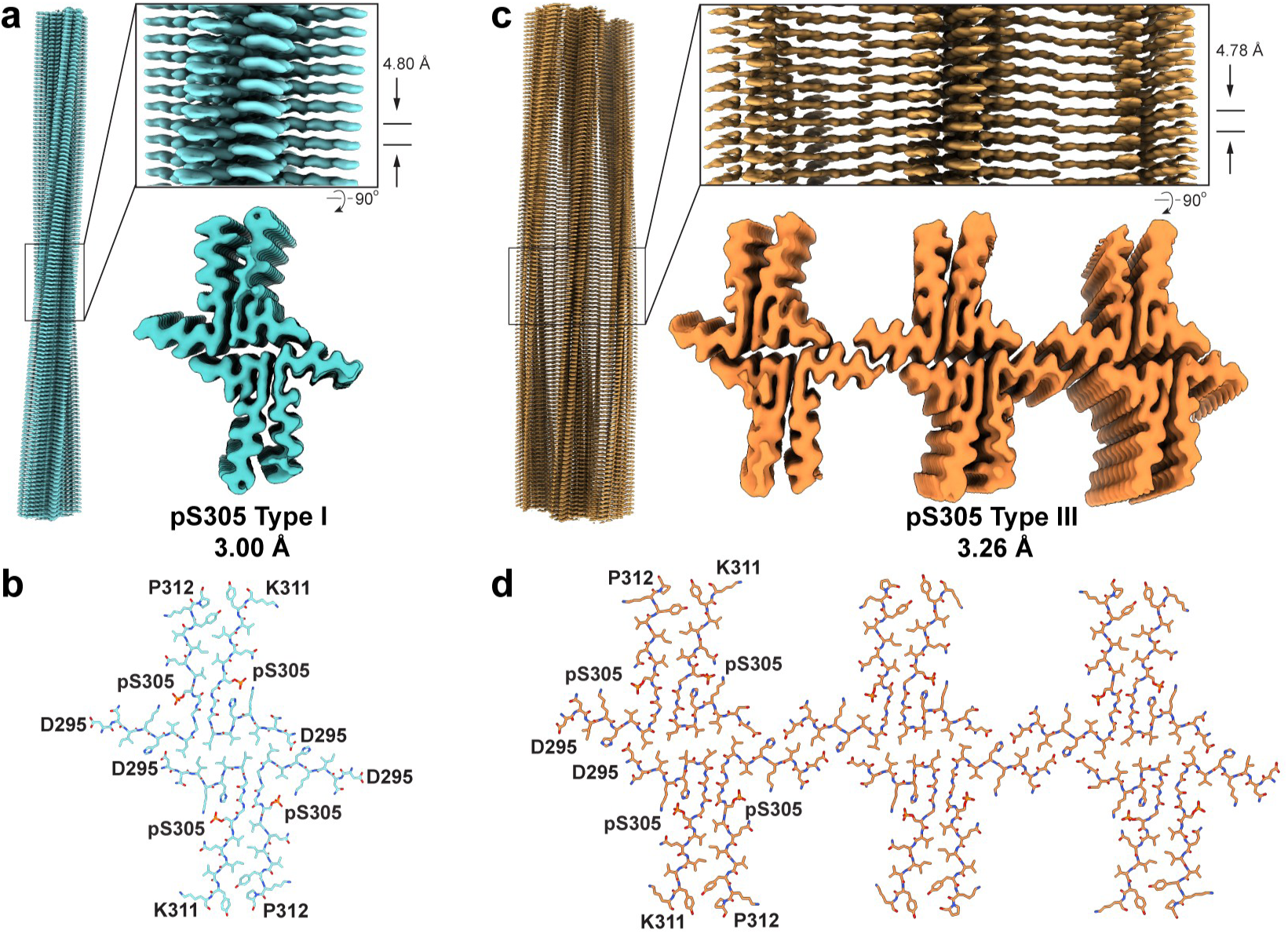
Phosphorylated S305 variant form distinct jR2R3-P301L fibril architectures. **a** and **c**, Cryo-EM reconstructions of pS305 Types I and III at overall resolutions of 3.00 and 3.26 Å, respectively, shown as filament, side and cross-sectional views. Axial β-strand spacings are indicated. **b** and **d**, Atomic models of pS305 Types I and III viewed down the fibril axis, illustrating the related protofilament fold and distinct higher-order associations.

**Extended Data Fig. 8.**
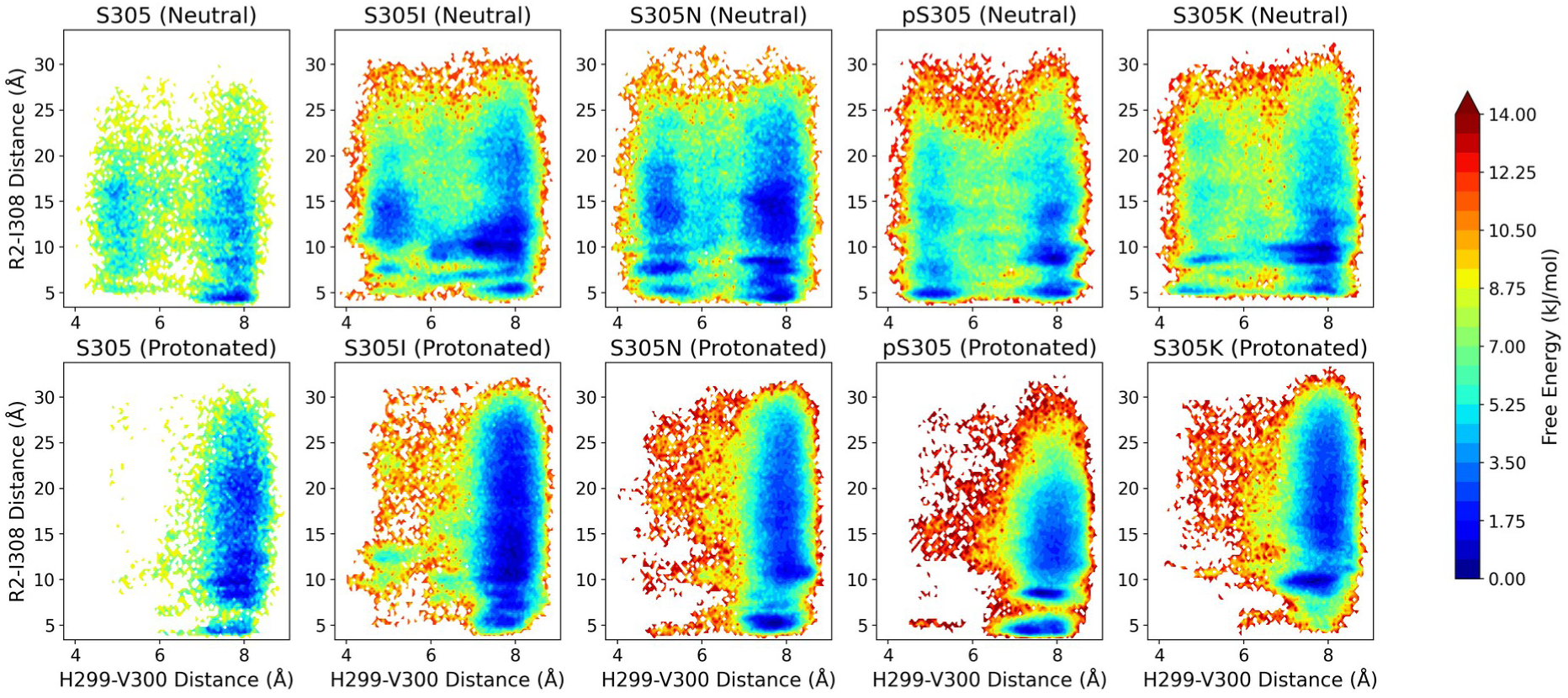
Two-dimensional free-energy landscapes over the switch and PHF6 proximity coordinates. Free energy landscapes of the 300 K ensemble for the five variants, with H299 neutral (top row) and protonated (bottom row). The horizontal axis is the switch coordinate, defined as the distance between the side-chain heavy-atom centers of mass of H299 and V300. The vertical axis is the R2 anchor–I308 distance, defined as the distance between the Cα centroid of R2 (I297-V300) and the side-chain heavy atom center of mass of I308. With H299 neutral, I308 occupies several discrete bands relative to R2 in both the packed and the released switch positions. With H299 protonated, the ensemble collapses onto the released switch position near 8 Å, and the R2–I308 distance broadens. Wild-type S305 is sampled more sparsely than for the substituted variants.

**Extended Data Fig. 9.**
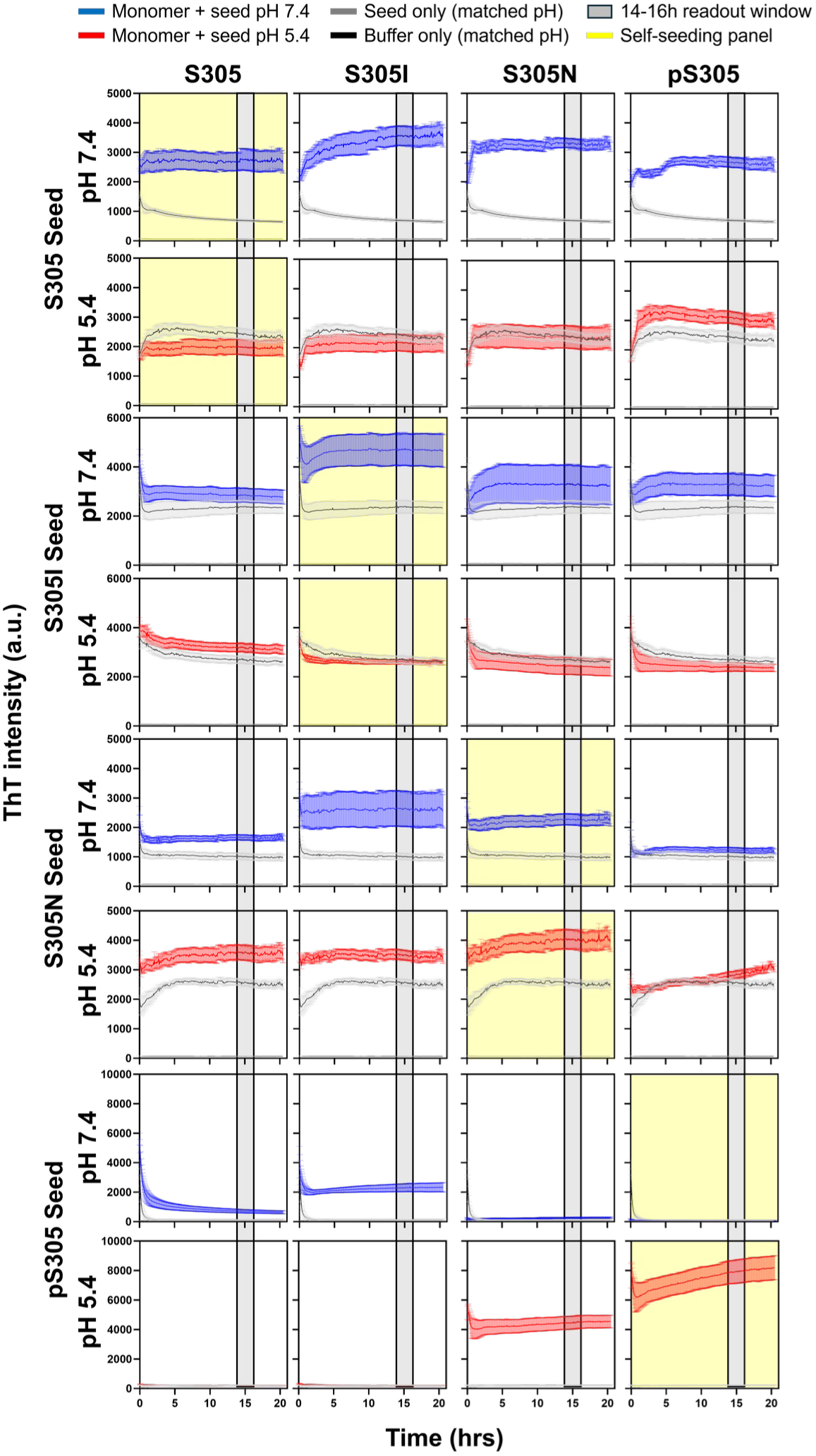
Every raw ThT trace in the in vitro seeding dataset. Eight rows (one fibril seed × its own pH 7.4 and pH 5.4 preparation) by four columns (the four monomers tested against that seed). Blue = monomer + seed at pH 7.4; red = monomer + seed at pH 5.4; grey = the seed-only control (matched pH); black = buffer-only (matched pH). The grey vertical band marks the 14–16 h readout window used throughout the analysis. Yellow panels are the self-seeding pairing (monomer type = seed type). Traces are mean ± SD across replicate wells. This is the raw, non-background-subtracted data underlying **Figure 6b** and **Supplementary Tables 2 and 3**, which report the seed-only-subtracted Δ instead.

**Extended Data Fig. 10.**
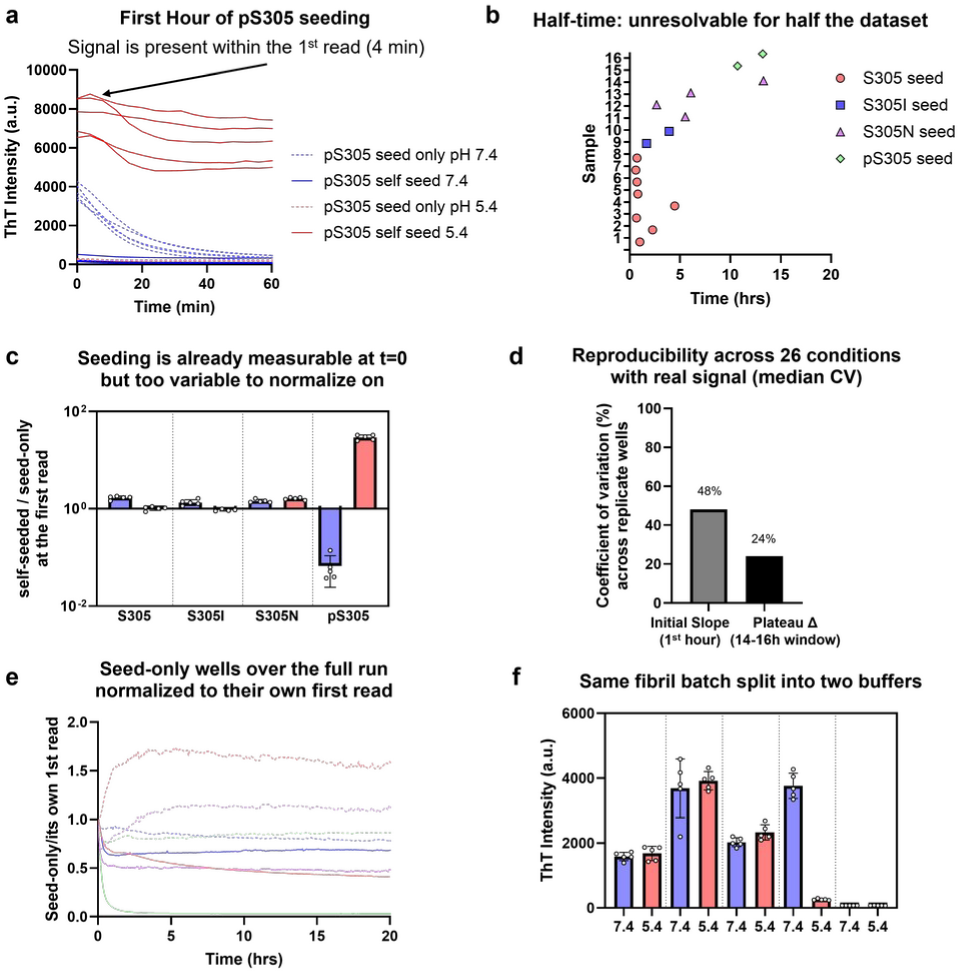
Why the plateau amplitude is the read-out. **a.** First hour of the largest-amplitude reaction in the dataset (pS305 seed + pS305 monomer) against its own seed-only control, at both pH. The self-seeded signal is already several-fold above the seed-only baseline within the first read (4 min), well before any resolvable kinetic phase. **b.** Half-time resolvability across all 32 seeded conditions, colored and shaped by seed identity. Half of the seeded conditions (16/32) show no net rise over their own starting value by the 14-16 h window and have no half-time to plot; the other 16 do have a resolvable half-time, but it spans 0.6-13.3 h, which is a twenty-fold range, not a shared timescale. Per-well seed/monomer/pH identities and values for all 32 conditions are given in the accompanying source data. **c.** Ratio of each self-seeded well to its own seed-only control at the first read: already condition-dependent for three of the four seeds (0.94-1.7x), and dramatically so for pS305 (29x at pH 5.4, 0.07x at pH 7.4), therefore, the first read cannot serve as a normalizer. **d.** Coefficient of variation across replicate wells for the 26 of 32 conditions with a real signal (|Δ| > 200 a.u.): median CV is 48% for the initial-hour slope versus 24% for the plateau Δ over the 14-16 h window; the amplitude is roughly twice as reproducible. Seed-only wells at pH 7.4 and pH 5.4 compared at the first read and over the run, each against the free-dye (buffer + ThT) control. **e.** The pH 5.4: pH 7.4 amplitude ratio at the first read is 1.06 (S305), 1.06 (S305I) and 1.15 (S305N) against 0.998 for free dye, so the dye response is close to pH-independent for these three fibrils and cross-pH amplitude comparison is permissible for them. For the pS305 fibril the ratio is 0.07, and no cross-pH amplitude comparison is made for that seed anywhere in this work. **f.** The same wells over the full run, each normalized to its own first read: pH 7.4 seed-only wells lose signal over time relative to their own start (S305/S305I settle near 0.5-0.7x; pS305 falls below 0.05x by 20 h), while pH 5.4 seed-only wells stay closer to their starting value (0.8-1.7x). This places the effect in the fibril population rather than in the dye, and is why every Δ in this SI is computed against a time-matched seed-only mean rather than a first-read-normalized one.

## Notes

https://github.com/samlobo/HydroMap

