## Supplementary Information for "Ser305 chemistry enables designed tau peptides to access disease-relevant fibril architectures"

#### Contents and citation map

| Item | Content | Cited from |
| --- | --- | --- |
| Supplementary Note 1 | S305N fibrils formed at pH 7.4 | Results, S305N section; Figure 1f,g legend |
| Supplementary Note 2 | Local match to the P301L and Pick folds | Results, S305N structure section |
| Supplementary Note 3 | Monomer ensembles and the H299 switch | Results, monomer simulations section |
| Supplementary Note 4 | Per-structure hydrophobic surfaces | Results, hydrophobicity section |
| Supplementary Note 5 | Analysis choices | Results, seeding paragraph |
| Supplementary Note 6 | Docking at contact region 1 | Results, seeding selectivity paragraph |
| Supplementary Note 7 | Lysine at 305 and the 3R proteoform | Discussion, S305K sentence |
| Supplementary Note 8 | Self-complement strands in the peptide fibrils | Discussion, peptide-platform paragraph |
| Supplementary Table 1 | Cryo-EM data collection, refinement and validation statistics | Results, structure sections; Methods |
| Supplementary Table 2 | Per-condition seeding: $\Delta$, 95% CI, Welch p and Tukey group; all ten panels | Results, seeding paragraph; Methods, Statistics |
| Supplementary Table 3 | Panel ANOVA and self-preference margins | Results, selectivity paragraph; Methods, Statistics |
| Supplementary Table 4 | Cellular cross-seeding, all four reporter lines | Results, cell-seeding paragraph |

#### Supplementary Note 1. S305N fibrils formed at pH 7.4

S305N forms fibrils at both pH 7.4 and pH 5.4, and fibril isolation from washing preparations recovered a similar fibril mass at the two pH values (86.8% at pH 7.4 versus 79.2% at pH 5.4). The 7.6-point difference is more consistent with a recovery effect than with a difference in fibril formation.

The two preparations nonetheless differ in quality. At pH 7.4 the negative-stain TEM shows bundled material rather than discrete filaments and the material is too poorly ordered for cryo-EM (Fig. 1g). At pH 5.4 the fibrils are discrete and well ordered, and these are the fibrils used for the cryo-EM structure and used as seeds throughout.

In ThT seeding assays, S305N seeds grown at pH 7.4 accelerated aggregation of all four monomers at pH 7.4 ($\Delta$ = +1,479 [1,163, 1,795] for S305, +1,832 [531, 3,133] for S305I, +1,581 [1,226, 1,937] for S305N and +467 [147, 788] for pS305 a.u.), but not at pH 5.4 ($\Delta$ between −437 and +5 a.u.), whereas seeds grown at pH 5.4 seeded at both pH values (Supplementary Table 2). The same $\Delta$ values, with their Tukey comparisons and self-preference margins, are in Supplementary Tables 2 and 3 (rows labelled S305N (7.4-grown)). At pH 7.4 the pS305 monomer is recruited less than the other three (Tukey $p$ = 0.012, 0.0020 and 0.0069 against S305, S305I and S305N), the other three do not differ from one another, and the 7.4-grown seed does not prefer its own monomer (self-preference margin +322 [−110, +754] a.u., $p = 0.089$). At pH 5.4 no pair of monomers differs (all Tukey $p > 0.5$).

S305N is therefore neither pH-insensitive nor pH-gated. Acidification does not switch aggregation on, but it determines how broadly the fibrils can propagate. Fibrils grown at pH 5.4 seed under both reaction conditions, whereas those grown at pH 7.4 seed only at pH 7.4. This distinction matters for the Discussion: for pS305, acidification determines whether aggregation occurs at all, while for S305N it determines what the resulting fibrils can propagate.

#### Supplementary Note 2. Local match to the P301L and Pick folds, and what it does not imply

The brain-derived P301L filament (PDB 9GG0) is a single protofilament spanning G271–T377, so it has no inter-protofilament packing; the comparison with pS305 is therefore between an intramolecular burial of the PHF6 face in the brain fold and an inter-protofilament apposition in the peptide fibril. The orientation classification used in the main text refers only to whether the VIY face points toward R2 or away from it, and on that basis both are R2-avoiding.

Within the jR2R3 region the S305N backbone and side-chain orientation most closely match the brain-derived Pick’s disease fold (PDB 6GX5). The resemblance is local. Pick’s Disease is a 3R fold in which exon 10 is excluded, so PHF6 there is preceded by R1 and residues 295-305 are absent, whereas the peptide retains the R2-R3 junction, making the residues that flank PHF6 (I297, V300, L301, N305) R2-derived with no counterpart in Pick. S305N therefore reproduces the local PHF6 conformation of the Pick fold within a 4R sequence context at the R2/R3 junction, while the complete protofilament architecture differs. MAPT S305N is a 4R tauopathy, the mutation increasing exon 10 inclusion, and its reported neuropathology includes spherical, Pick body-like tau inclusions. The local Pick-like PHF6 fold adopted by the S305N peptide is consistent with that morphology and offers a candidate structural correlate for Pick body-like inclusions arising in a 4R context, although no patient-derived S305N fibril structure has been determined.

#### Supplementary Note 3. Monomer ensembles and the H299 switch

*This note carries the material behind the summary sentence in the monomer-simulation section of the Results: the reaction coordinate tested for a variant-specific bias in the position of PHF6 relative to R2.*

Replica-exchange molecular dynamics of monomeric jR2R3-P301L and of the S305I, S305N, pS305 and S305K variants, with H299 modelled neutral or protonated, give one feature common to all five variants: protonation switches the identity of the preferred H299 contact partner. Neutral H299 contacts V300, its C-terminal neighbor. Protonated H299 contacts I297 instead, two residues upstream. In pS305 an additional H299-pS305 contact appears in the protonated state and becomes the dominant one.

A further coordinate was examined to ask whether the PHF6 orientation seen in the fibrils is already selected in the monomer, and it does not separate the variants. We project the free energy into the distance from the R2 anchor, the center of mass of the I297–V300 $C\alpha$ atoms, to the side-chain center of mass of I308. This reaction coordinate was combined with the H299–V300 switch distance in two dimensions (Extended Data Fig. 8). With H299 neutral, I308 visits several discrete bands relative to R2 and does so across the whole range of the switch coordinate, in both the packed and the released switch positions. With H299 protonated, the ensemble collapses onto the released switch position while the R2–I308 distance spreads more broadly. Free-energy landscapes were computed as $F(r) = -k_BT \ln P(r)$ from the 300 K replica ensemble.

This free energy landscape is reported because it bounds what the monomer ensembles can be said to encode. The protonation switch is common to all five variants, and the PHF6-orientation coordinate does not distinguish them, so the orientation differences between the folds of Figs 2 and 3 are not selected in the soluble monomer within the resolution of these simulations. We read them instead as resolved during nucleation and higher-order assembly.

One limitation should be stated. The simulations resolve the H299–305 contact clearly only for pS305, although the ThT data show that both pS305 and S305N respond to pH: pS305 for whether it aggregates at all, S305N for whether the fibrils that form are ordered and propagation-competent. We attribute this to the force field rather than to an absence of the contact in S305N. Phosphoserine carries a full –2 charge, so its attraction to a protonated H299 is a strong electrostatic contact that a fixed-charge model handles well. The N305 amide is neutral and makes a weaker, more specific hydrogen bond; fixed-charge models tend to under-count contacts of this kind, over-solvating the amide and having no electronic polarization to hold the bond in place. For S305N we therefore take the contact from experiment and rely on the simulations for the cases they capture well, the neutral H299 and fully charged pS305 states.

The simulations therefore identify the gate itself: protonating H299 releases the V300 contact that holds the pinch shut, the molecular event underlying the pH dependence of aggregation. The switch is uniform across the five variants and therefore cannot by itself account for their differing aggregation behavior; what the chemistry at 305 sets is whether that release is needed. Acidification is required for pS305 to assemble at all and gives S305N markedly more vigorous and propagation-competent assembly, while S305 and S305I open at either pH.

#### Supplementary Note 4. Per-structure hydrophobic surfaces

Cited from the Results, hydrophobicity section.

In the previously determined S305 fibril (Vigers et al. 2025) and in S305I, the core strand buries the V306/I308/Y310 surface within the protofilament, against the N-terminal half, creating a self-contained hydrophobic core with the odd-numbered Q307, V309 and K311 residues exposed to the complement strand.

In S305N and pS305 the R2-avoiding PHF6 orientation presents the same surface at the inter-protofilament interface, driving the lateral strand contacts that produce ribbons.

The interface is comparably hydrophobic in either orientation, so hydrophobicity does not by itself distinguish the folds. VIY orientation determines where the hydrophobic interface forms, and that interface then locks the orientation into the assembled fibril, amplifying the modest monomer-level bias into the defined fold that a seed must reproduce.

### Supplementary Note 5. Analysis choices

#### Choice of read-out.

Amyloid kinetics are usually summarized by a lag time, a half-time, a maximum growth rate, or a plateau amplitude. Seeded reactions of the kind used here do not resolve into a clean sigmoidal rise: across all 32 seeded conditions of the main matrix (the plate with the S305N seed grown at pH 7.4 is analysed separately in Supplementary Note 1), 16 show no net increase over their own starting value by the 14-16 h window at all and the raw trace is dominated by a settling transient in the first read(s) rather than by seeding-driven growth. Of the remaining 16, a half-time can be defined, but it spans 0.6-13.3 h, a twenty-fold range with no shared timescale; even the single largest-amplitude reaction in the dataset (pS305 self-seeded at pH 5.4) is already several-fold above its own seed-only baseline within the first read (Extended Data Fig. 10a), leaving only a modest residual rise over the following 13 h rather than a clean kinetic phase to fit. The initial slope, the one rate-like quantity that can be extracted from every trace, has a median coefficient of variation of 48% across replicate wells (26 conditions with a real signal), against 24% for the plateau amplitude $\Delta$ over the 14-16 h window (Extended Data Fig. 10d). The amplitude is therefore not merely the convenient choice but the only quantity in this dataset that is both defined everywhere and roughly twice as reproducible as the alternative; it reports the mass of ThT-positive fibril formed, which is the quantity the seeding comparison is about. The 14–16 h window mean is also preferred: across the 40 conditions of the main matrix (32 seeded plus 8 seed-only), windowing changed the between-well SD only slightly (median ratio of window to single-read SD 0.988, with a reduction in 55% of conditions), and the traces are close to flat across the window (median absolute drift 0.46% of the well mean per hour, largest 2.29% per hour), so the window mean is a stable summary of the plateau (read-out window sheet of the source data).

#### Aggregation versus seeding.

De novo aggregation of monomer requires primary nucleation and shows a lag phase whose length is the informative parameter. Seeding supplies the nuclei, so the reaction starts in the elongation regime and the informative parameter becomes how much monomer the supplied ends can convert. The seed-only control is what separates the two: it carries the fluorescence of the added fibril itself, including any further growth of that fibril in the absence of added monomer, so the difference between a seeded well and its seed-only control isolates the monomer that was recruited.

#### Difference rather than ratio.

Because the amount of seed cannot be controlled precisely between plates, the seed-only level differs between conditions, and a ratio to the seed-only level distorts the comparison. The S305N seed is the clearest case: self-seeding gives $\Delta = 1426$ a.u. at pH 5.4 and $\Delta = 1299$ a.u. at pH 7.4, two nearly equal amounts of recruited monomer, but expressed as percentages of their own controls these become +56% and +143% purely because the denominators (seed-only means after blank subtraction) are 2537 and 911 a.u. The difference is reported instead, in the original units, with the seed-only variability shown explicitly as the $\pm 2$ SD band.

#### No normalization to the first read.

The ratio of a self-seeded well to its own seed-only control at the first read, $R(0)$, spans 0.07-29x across the dataset, visualized directly for the largest reaction in Extended Data Fig. 10a, and condition-dependent even within a single pH before any cross-pH comparison is made. Dividing by the first read would therefore impose a condition-dependent rescaling of the whole trace that has nothing to do with seeding efficiency. The first read is reported as a quality-control quantity only (Extended Data Fig. 10c) and is never used as a denominator.

#### Blank subtraction.

The seeded and seed-only means tabulated in Supplementary Table 2 are raw well means and are not buffer-subtracted; the buffer-only wells read about 64 a.u. in the 14–16 h window at both pH values. Every seeded well is compared with seed-only wells on the same plate and pH, so the same blank applies to both and cancels in $\Delta$. $\Delta$, $SE(\Delta)$, the confidence intervals, the Welch p-values and the Tukey comparisons are therefore unaffected by blank subtraction. Where a quantity depends on the absolute level, as in the percentages of control quoted above, blank-subtracted levels are used (S305N seed-only means of 2537 and 911 a.u. at pH 5.4 and 7.4, against 2601 and 975 a.u. unsubtracted).

#### Wells and exclusions.

In the in vitro seeding experiments of Supplementary Tables 2 and 3, including the plate with the S305N seed grown at pH 7.4 ($n = 3$ wells per group), no well was excluded: every well with a recorded read-out is included. Five conditions have four seeded wells instead of five (S305I seed: S305N and pS305 at pH 7.4, S305 and S305I at pH 5.4; S305N seed: pS305 at pH 7.4) because no read-out was recorded for the fifth well, so these conditions have four replicates. In the repeat nucleation assay (source data), the S305I wells at pH 5.4 ($n = 3$) and pH 4.4 ($n = 4$) were missed during pipetting and have no seeding data.

#### Cross-pH comparison

ThT quantum yield can depend on pH, so before comparing amplitudes across pH the dye response itself has to be checked. The seed-only wells provide that check internally: the pH 5.4 : pH 7.4 amplitude ratio at the first read is 1.06 (S305), 1.06 (S305I) and 1.15 (S305N) against 0.998 for free dye, close enough to unity that amplitudes at the two pH values are comparable for these three fibrils. For the pS305 fibril the ratio is 0.07, and no cross-pH amplitude comparison is made for that seed. Within a single pH, all comparisons remain valid for all four seeds. Separately, the pH 7.4 seed-only wells lose signal over the run relative to their own first read (S305/S305I settle near 0.5-0.7x, pS305 falls below 0.05x by 20 h), while pH 5.4 seed-only wells stay closer to their starting value (0.8-1.7x; Extended Data Fig. 10f). This places the effect in the fibril population rather than in the dye, and is exactly why every $\Delta$ in this SI is computed against a time-matched seed-only mean rather than a first-read-normalized one.

#### Internal null conditions.

Several conditions in the dataset are effectively null and bound the contribution of spontaneous aggregation without a separate experiment. In cells, seeding ranges down to

0.00–2.29% puncta-positive. In vitro, the upper 95% confidence limit of $\Delta$ is 7, 13, 132 and 77 a.u. for the four monomers at pH 5.4, and 126 a.u. for the pS305 monomer at pH 7.4 (Supplementary Table 2). The one exception is the S305I monomer at pH 7.4, which aggregates without added seed and is therefore not bounded internally. In the pH-range run, the single S305I well incubated with neither heparin nor seed reached 730 a.u. at 20 h (mean of the last 10 reads; about 11-fold the signal of the buffer-only well on the same plate, 66 a.u., and well above the 61–65 a.u. of the wells with the other five monomers under the same conditions; source data, “No-hep endpoint”). This is one well per condition, so the value shows that the monomer aggregates without seed but aggregates without heparin at pH 8.4 and pH 6.4 as well (372 and 1,175 a.u. against about 65 a.u. for buffer), so the behaviour is not confined to one plate. Each is a single well, so none is a replicated estimate of the size of the effect.

#### Replicate structure.

The wells within a plate are technical replicates: they share a monomer preparation, a fibril preparation and a plate. The confidence intervals reported here therefore describe the precision of the measurement on this material, not the variability between independent preparations, and are labelled as such throughout. Independent biological replicates are reported separately. Reporting the interval rather than a bare p-value follows the estimation-statistics recommendations of Cumming (2014) and Ho et al. (*Nature Methods* 2019).

#### Seeding methodology and per-panel statistics.

Fibril seeds from each aggregation-competent variant (S305, S305I, S305N, pS305) were added at equal mass to freshly dissolved monomer of each of the four, at pH 7.4 and pH 5.4. Seeding is reported as the difference $\Delta$ between the mean ThT amplitude over the 14-16 h window and the mean of the seed-only wells run on the same plate at the same pH, with 95% confidence intervals from $n = 3$-5 wells ($n = 3$ for the S305N seed grown at pH 7.4, Supplementary Note 1). The reasons for using the plateau amplitude rather than a lag time, a half-time or a ratio to the seed-only level are set out above.

At each seed's non-optimal pH the seed-only wells themselves grow strongly, so $\Delta$ measured against that control is small or negative and the panel cannot resolve which monomer the seed prefers. This is a limit of the assay at that pH and not a statement that the monomers are incompetent: the seed-only levels are 2,576 a.u. for S305 and 3,058 for S305I at pH 5.4, against 626 and 2,378 at pH 7.4. The one condition in which a monomer really is incompetent is pS305 at pH 7.4, where the seed-only level is 56 and $\Delta = +3$. That panel is also flagged in the source data as an unstable plate, so its values are treated as provisional throughout. In that same panel the pS305 seed gives $\Delta = +2{,}183$ against S305I monomer, but this is not read as templating: S305I monomer aggregates spontaneously at pH 7.4 with a 0.11 h lag and is the one condition in the dataset not bounded by an internal null, and the same seed gives $\Delta \approx 0$ against S305I monomer at pH 5.4, where it is otherwise at its most active.

Selectivity is reported as a within-panel margin: for each seed at each pH, the difference between the seed's own monomer and the mean of the three non-self monomers. At the pH at which each variant assembles well, all three substituted fibrils rank their own monomer first of four: S305I at pH 7.4 by 1,767 +/- 366 a.u. (95% CI 875-2,658; $p = 0.003$), S305N at pH 5.4 by 723 +/- 154 (325-1,121; $p = 0.006$) and pS305 at pH 5.4 by 6,311 +/- 403 (5,221-7,401; p = 6 x 10^-5). The parent S305 fibril is the exception: at pH 7.4 its own monomer ranks third of four, with S305I and S305N monomers recruited more efficiently than the serine-305 peptide itself (margin -428; $p = 0.046$). In the non-optimal-pH panels the margin is not resolvable - S305I at pH 5.4 gives -61 ($p = 0.48$) - and pS305 at pH 7.4 has no self-signal to compare against. The complete matrix is in Supplementary Table 2 and the per-seed margins in Supplementary Table 3.

The mixed strand arrangement of the parent fibril is a property of the synthetic peptide. In patient-derived fibrils every strand within a protofilament adopts the same VIY orientation, so the permissiveness reported here for the parent is not expected of a brain-derived seed.

Two limitations. Seeds were normalized by mass, which does not guarantee equal fibril-end counts across polymorphs of differing packing density; the consistency of the preferences across the in vitro and cellular assays argues against a normalization artefact. And one asymmetry is unexplained: at pH 5.4 the pS305 seed templates S305N monomer well ($\Delta$ = +4,251) while the S305N seed does not reciprocate ($\Delta$ = +234 for pS305 monomer).

#### Supplementary Note 6. Docking at contact region 1

Cited from the Results, seeding selectivity section.

The jR2R3-P301L segment, like the R2/R3 junction it models, is among the first regions of tau to nucleate and stack. Within this segment PHF6 stacks first, and the site around V300–L301 is the dominant interaction hotspot, contact region 1 (CR1), for the initial docking contact, which is followed by folding and locking down of the β-sheet (Han et al. 2026).

Because docking is initiated at CR1, the face that PHF6 presents relative to the rest of the peptide sets what an incoming monomer meets at the growing end. The orientation of the hydrophobic VIY face (V306, I308, Y310) toward or away from R2 is therefore the geometric descriptor used in the main text to distinguish the folds. Which monomers a given fibril recruits is determined separately, by the set of residues buried at the interface.

#### Supplementary Note 7. Lysine at 305 and the 3R proteoform

Substitution of S305 with lysine (S305K) places a residue found at the equivalent position in the first repeat of 3R tau. This peptide blocks assembly and abolished fibril formation under every condition tested here. In full-length cellular tau, the same single substitution prevented seeding by the otherwise 4R-selective jR2R3-P301L peptide, rendering the recipient 3R-like at that one site (Longhini et al. 2024). The two results are independent: one concerns whether the peptide can assemble, the other whether an assembled peptide can template a larger protein. Together they identify 305 as a position at which one side chain controls both assembly and recognition.

#### Supplementary Note 8. Self-complement strands in the peptide fibrils

Cited from the Discussion, peptide-platform paragraph.

The peptide fibrils consistently recruit self-complement strands. This suggests that the peptide adapts to the absence of the flanking repeat domains by generating alternative stabilizing interactions. Rather than representing nonspecific packing artifacts, these complementary strands likely substitute for contacts normally provided by neighboring repeat regions in full-length tau, enabling the peptide to preserve the essential structural organization of the R2/R3 junction.

Supplementary Table 1 | Cryo-EM data collection, refinement and validation statistics. Accession codes beneath each heading are the PDB entry followed by the EMDB map. S305I Type 4 and S305N Types 2 and 3 were reconstructed but not modelled, so model refinement, model composition, B factors, r.m.s. deviations and validation statistics are reported for the eight modelled structures only.

| | **S305I Type 1** (12VG, EMD-76778) | **S305I Type 2** (12VI, EMD-76780) | **S305I Type 3** (12VK, EMD-76782) | **S305I Type 4** | **pS305 Type 1** (12VN, EMD-76785) | **pS305 Type 2** (12VO, EMD-76786) | **pS305 Type 3** (12VP, EMD-76787) | **S305N Type 1** (12VL, EMD-76783) | **S305N Type 2** | **S305N Type 3** |
| --- | --- | --- | --- | --- | --- | --- | --- | --- | --- | --- |
| **Data acquisition** | | | | | | | | | | |
| Electron gun | Krios G3 | Krios G3 | Krios G3 | Krios G3 | Krios G3 | Krios G3 | Krios G3 | Krios G3 | Krios G3 | Krios G3 |
| Detector | K3 | K3 | K3 | K3 | K3 | K3 | K3 | K3 | K3 | K3 |
| Energy filter slit (eV) | 20 | 20 | 20 | 20 | 20 | 20 | 20 | 20 | 20 | 20 |
| Magnification | 105,000 | 105,000 | 105,000 | 105,000 | 105,000 | 105,000 | 105,000 | 105,000 | 105,000 | 105,000 |
| Voltage (kV) | 300 | 300 | 300 | 300 | 300 | 300 | 300 | 300 | 300 | 300 |
| Electron dose ($e-/Å^2$) | 50 | 50 | 50 | 50 | 50 | 50 | 50 | 50 | 50 | 50 |
| Defocus range (μm) | −1.2 to −1.8 | −1.2 to −1.8 | −1.2 to −1.8 | −1.2 to −1.8 | −1.2 to −1.8 | −1.2 to −1.8 | −1.2 to −1.8 | −1.2 to −1.8 | −1.2 to −1.8 | −1.2 to −1.8 |
| Pixel size (Å) | 0.828 | 0.828 | 0.828 | 0.828 | 0.828 | 0.828 | 0.828 | 0.828 | 0.828 | 0.828 |
| **Map refinement** | | | | | | | | | | |
| Symmetry imposed | C1 | C1 | C1 | C1 | C1 | C1 | C1 | C1 | C1 | C1 |
| Initial particle images (no.) | 547,403 | 547,403 | 547,403 | 547,403 | 268,236 | 268,236 | 268,236 | 425,845 | 425,845 | 425,845 |
| Final particle images (no.) | 25,813 | 70,504 | 168,274 | 89,544 | 27,645 | 113,691 | 75,506 | 43,929 | 49,075 | 53,640 |
| Map resolution (Å) | 3.31 | 2.90 | 2.36 | 2.60 | 3.07 | 2.68 | 3.26 | 3.12 | 3.65 | 3.90 |
| FSC threshold | 0.143 | 0.143 | 0.143 | 0.143 | 0.143 | 0.143 | 0.143 | 0.143 | 0.143 | 0.143 |
| Helical twist (°) | −1.315 | 179.170 | 179.593 | 179.625 | 179.633 | 179.596 | 179.683 | 179.662 | −0.739 | −0.474 |
| Crossover distance | 650 | 525 | 1053 | 1142 | 1177 | 1065 | 1357 | 1283 | 1211 | 1766 |
| Helical rise (Å) | 4.75 | 2.42 | 2.38 | 2.38 | 2.40 | 2.39 | 2.39 | 2.41 | 4.97 | 4.65 |
| **Model refinement** | | | | | | | | | | |
| Model resolution (Å) | 3.31 | 2.94 | 2.50 | | 2.99 | 2.65 | 3.07 | 3.12 | | |
| FSC threshold | 0.5 | 0.5 | 0.5 | | 0.5 | 0.5 | 0.5 | 0.5 | | |
| Map sharpening B factor ($Å^2$) | −50 | −50 | −50 | | −50 | −50 | −50 | −50 | | |
| **Model composition** | | | | | | | | | | |
| Non-hydrogen atoms | 1011 | 1260 | 1775 | | 1255 | 2710 | 4065 | 1410 | | |
| Protein residues | 138 | 165 | 235 | | 175 | 350 | 525 | 186 | | |
| Ligands | 0 | 0 | 0 | | 0 | 0 | 0 | 0 | | |
| **B factors ($Å^2$)** | | | | | | | | | | |
| Protein | 80.3 | 70.5 | 65.4 | | 52.0 | 60.9 | 104.8 | 78.7 | | |

| | | | | | | | | |
|---|---|---|---|---|---|---|---|---|
| **R.m.s. deviations** | | | | | | | | |
| Bond lengths (Å) | 0.0111 | 0.0093 | 0.0075 | | 0.0161 | 0.0173 | 0.0179 | 0.0101 |
| Bond angles (°) | 1.78 | 1.62 | 1.44 | | 1.96 | 2.19 | 2.24 | 1.67 |
| **Validation** | | | | | | | | |
| MolProbity score | 2.19 | 2.20 | 1.40 | | 1.92 | 2.01 | 2.10 | 1.27 |
| Clashscore | 11.59 | 9.45 | 5.71 | | 4.02 | 5.12 | 5.97 | 1.04 |
| Poor rotamers (%) | 0.00 | 0.00 | 0.00 | | 0.00 | 0.00 | 1.23 | 0.00 |
| **Ramachandran plot** | | | | | | | | |
| Favored (%) | 87.50 | 82.76 | 97.56 | | 80.00 | 80.00 | 82.67 | 92.59 |
| Allowed (%) | 12.50 | 17.24 | 2.44 | | 20.00 | 20.00 | 17.33 | 7.41 |
| Disallowed (%) | 0 | 0 | 0 | | 0 | 0 | 0 | 0 |

Supplementary Table 2 | In vitro ThT cross-seeding: amplitude change, confidence intervals and within-panel comparisons. Δ is the mean seeded amplitude over the 14–16 h window minus the mean of the seed-only wells on the same plate at the same pH. SE(Δ) is propagated assuming unequal variances; the 95% CI and df follow Welch–Satterthwaite and p is a two-tailed Welch t-test against the seed-only control. Tukey group is a compact letter display from one-way ANOVA followed by Tukey HSD across the four monomers within each seed × pH panel; monomers sharing a letter do not differ at $p = 0.05$. Shaded rows are the self-seeding pairing and an asterisk marks the pH at which each fibril was formed. Wells are technical replicates on one plate. Panel ANOVA and self-preference margins are in Supplementary Table 3; per-well values are in the source data.

| Seed fibril | Reaction pH | Monomer | n (seeded / control) | Seed-only mean (a.u.) | Seeded mean (a.u.) | Δ (a.u.) | 95% CI | Welch df | Welch p | Tukey group |
|---|---|---|---|---|---|---|---|---|---|---|
| S305 (formed pH 7.4) | 7.4 * | S305 | 5 / 5 | 689 | 2742 | +2053 | 1629 to 2476 | 4.14 | 0.0002 | b |
| S305 (formed pH 7.4) | 7.4 * | S305I | 5 / 5 | 689 | 3557 | +2868 | 2462 to 3274 | 4.15 | <0.0001 | a |
| S305 (formed pH 7.4) | 7.4 * | S305N | 5 / 5 | 689 | 3301 | +2612 | 2420 to 2803 | 4.66 | <0.0001 | a |
| S305 (formed pH 7.4) | 7.4 * | pS305 | 5 / 5 | 689 | 2654 | +1964 | 1764 to 2165 | 4.60 | <0.0001 | b |
| S305 (formed pH 7.4) | 5.4 | S305 | 5 / 5 | 2639 | 1841 | -798 | -1133 to -463 | 6.53 | 0.0009 | c |
| S305 (formed pH 7.4) | 5.4 | S305I | 5 / 5 | 2639 | 2169 | -470 | -824 to -116 | 6.30 | 0.0171 | b |
| S305 (formed pH 7.4) | 5.4 | S305N | 5 / 5 | 2639 | 2403 | -236 | -702 to 230 | 5.37 | 0.2549 | b |
| S305 (formed pH 7.4) | 5.4 | pS305 | 5 / 5 | 2639 | 3076 | +437 | 169 to 705 | 7.62 | 0.0057 | a |
| S305I (formed pH 7.4) | 7.4 * | S305 | 5 / 5 | 2441 | 2524 | +83 | -372 to 538 | 7.26 | 0.6816 | b |
| S305I (formed pH 7.4) | 7.4 * | S305I | 5 / 5 | 2441 | 4705 | +2264 | 1378 to 3151 | 4.96 | 0.0013 | a |
| S305I (formed pH 7.4) | 7.4 * | S305N | 4 / 5 | 2441 | 3006 | +565 | -755 to 1885 | 3.42 | 0.2827 | b |
| S305I (formed pH 7.4) | 7.4 * | pS305 | 4 / 5 | 2441 | 3286 | +845 | 188 to 1503 | 4.55 | 0.0221 | b |
| S305I (formed pH 7.4) | 5.4 | S305 | 4 / 5 | 3123 | 3186 | +63 | -736 to 862 | 4.67 | 0.844 | a |
| S305I (formed pH 7.4) | 5.4 | S305I | 4 / 5 | 3123 | 2614 | -509 | -1315 to 297 | 4.18 | 0.157 | b |
| S305I (formed pH 7.4) | 5.4 | S305N | 5 / 5 | 3123 | 2439 | -684 | -1500 to 132 | 6.52 | 0.0872 | b |
| S305I (formed pH 7.4) | 5.4 | pS305 | 5 / 5 | 3123 | 2401 | -721 | -1520 to 77 | 4.70 | 0.0674 | b |
| S305N (formed pH 5.4) | 7.4 | S305 | 5 / 5 | 975 | 1657 | +683 | 558 to 808 | 7.90 | <0.0001 | b |
| S305N (formed pH 5.4) | 7.4 | S305I | 5 / 5 | 975 | 2634 | +1659 | 923 to 2396 | 4.15 | 0.0031 | a |
| S305N (formed pH 5.4) | 7.4 | S305N | 5 / 5 | 975 | 2274 | +1299 | 1072 to 1527 | 5.44 | <0.0001 | a |
| S305N (formed pH 5.4) | 7.4 | pS305 | 4 / 5 | 975 | 1250 | +275 | 151 to 400 | 6.74 | 0.0013 | b |
| S305N (formed pH 5.4) | 5.4 * | S305 | 5 / 5 | 2601 | 3580 | +979 | 668 to 1290 | 4.43 | 0.0007 | b |
| S305N (formed pH 5.4) | 5.4 * | S305I | 5 / 5 | 2601 | 3498 | +896 | 698 to 1094 | 5.03 | <0.0001 | b |
| S305N (formed pH 5.4) | 5.4 * | S305N | 5 / 5 | 2601 | 4027 | +1426 | 1023 to 1828 | 4.26 | 0.0005 | a |
| S305N (formed pH 5.4) | 5.4 * | pS305 | 5 / 5 | 2601 | 2835 | +234 | 79 to 389 | 5.64 | 0.0107 | c |
| pS305 (formed pH 5.4) | 7.4 | S305 | 5 / 5 | 120 | 706 | +586 | 423 to 750 | 4.02 | 0.0006 | b |
| pS305 (formed pH 5.4) | 7.4 | S305I | 5 / 5 | 120 | 2303 | +2183 | 1807 to 2558 | 4.00 | <0.0001 | a |
| pS305 (formed pH 5.4) | 7.4 | S305N | 5 / 5 | 120 | 261 | +141 | 91 to 191 | 4.19 | 0.0013 | c |
| pS305 (formed pH 5.4) | 7.4 | pS305 | 5 / 5 | 120 | 123 | +3 | -119 to 126 | 4.03 | 0.9473 | c |
| pS305 (formed pH 5.4) | 5.4 * | S305 | 5 / 5 | 223 | 209 | -14 | -35 to 7 | 7.49 | 0.1554 | c |
| pS305 (formed pH 5.4) | 5.4 * | S305I | 5 / 5 | 223 | 210 | -13 | -39 to 13 | 7.73 | 0.2834 | c |
| pS305 (formed pH 5.4) | 5.4 * | S305N | 5 / 5 | 223 | 4474 | +4251 | 3639 to 4862 | 4.01 | <0.0001 | b |
| pS305 (formed pH 5.4) | 5.4 * | pS305 | 5 / 5 | 223 | 7942 | +7719 | 6620 to 8817 | 4.00 | <0.0001 | a |
| S305N (formed pH 7.4) | 7.4 | S305 | 3 / 3 | 1678 | 3157 | +1479 | 1163 to 1795 | 3.97 | 0.0002 | a |
| S305N (formed pH 7.4) | 7.4 | S305I | 3 / 3 | 1678 | 3510 | +1832 | 531 to 3133 | 2.26 | 0.0245 | a |
| S305N (formed pH 7.4) | 7.4 | S305N | 3 / 3 | 1678 | 3259 | +1581 | 1226 to 1937 | 2.04 | 0.0026 | a |
| S305N (formed pH 7.4) | 7.4 | pS305 | 3 / 3 | 1678 | 2145 | +467 | 147 to 788 | 2.44 | 0.0217 | b |
| S305N (formed pH 7.4) | 5.4 | S305 | 3 / 3 | 3635 | 3623 | -12 | -198 to 174 | 3.98 | 0.8683 | a |
| S305N (formed pH 7.4) | 5.4 | S305I | 3 / 3 | 3635 | 3198 | -437 | -622 to -251 | 3.99 | 0.0028 | a |
| S305N (formed pH 7.4) | 5.4 | S305N | 3 / 3 | 3635 | 3640 | +5 | -1748 to 1758 | 2.05 | 0.9912 | a |
| S305N (formed pH 7.4) | 5.4 | pS305 | 3 / 3 | 3635 | 3615 | -19 | -318 to 279 | 3.09 | 0.8512 | a |

Supplementary Table 3 | Panel ANOVA and self-preference margins. One-way ANOVA across the four monomers within each seed × pH panel. The self-preference margin is Δ for the fibril’s own monomer minus the mean of Δ for the three non-self monomers, with SE propagated from all four conditions and df by Welch–Satterthwaite; a positive margin means the fibril amplifies its own monomer more than it amplifies the average of the other three. The final column applies the stricter criterion that the self pairing is the single highest mean and differs from each of the other three in the Tukey comparisons of Supplementary Table 2. An asterisk marks the pH at which each fibril was formed.

| Seed fibril | Reaction pH | ANOVA F | ANOVA df | ANOVA p | Δ self (a.u.) | Mean Δ of other three (a.u.) | Margin (a.u.) | 95% CI | p | Own monomer alone in top group |
| --- | --- | --- | --- | --- | --- | --- | --- | --- | --- | --- |
| S305 (formed pH 7.4) | 7.4 * | 13.76 | 3, 16 | 0.0001 | +2053 | +2481 | -428 | -845 to -12 | 0.0458 | No |
| S305 (formed pH 7.4) | 5.4 | 16.12 | 3, 16 | <0.0001 | -798 | -90 | -708 | -1041 to -375 | 0.0013 | No |
| S305I (formed pH 7.4) | 7.4 * | 11.25 | 3, 14 | 0.0005 | +2264 | +498 | +1767 | 875 to 2658 | 0.0028 | Yes |
| S305I (formed pH 7.4) | 5.4 | 9.04 | 3, 14 | 0.0014 | -509 | -447 | -61 | -246 to 123 | 0.4777 | No |
| S305N (formed pH 5.4) | 7.4 | 16.21 | 3, 15 | <0.0001 | +1299 | +872 | +427 | 145 to 709 | 0.008 | No |
| S305N (formed pH 5.4) | 5.4 * | 22.70 | 3, 16 | <0.0001 | +1426 | +703 | +723 | 325 to 1121 | 0.0056 | Yes |
| pS305 (formed pH 5.4) | 7.4 | 166.74 | 3, 16 | <0.0001 | +3 | +970 | -967 | -1116 to -818 | <0.0001 | No |
| pS305 (formed pH 5.4) | 5.4 * | 272.81 | 3, 16 | <0.0001 | +7719 | +1408 | +6311 | 5221 to 7401 | <0.0001 | Yes |
| S305N (formed pH 7.4) | 7.4 | 12.71 | 3, 8 | 0.0021 | +1581 | +1259 | +322 | -110 to 754 | 0.0893 | No |
| S305N (formed pH 7.4) | 5.4 | 1.00 | 3, 8 | 0.4409 | +5 | -156 | +161 | -1603 to 1925 | 0.7353 | No |

Supplementary Table 4 | Cellular cross-seeding of mClover3-Tau187-P301L reporter lines. H4 neuroglioma lines expressing mClover3-Tau187-P301L and differing only at residue 305 were transduced with sonicated fibrils of each variant. Values are the percentage of puncta-positive cells scored per imaging field without normalization, three fields per well across five independent cultures, with every field included. SD is the between-field standard deviation and the 95% CI is derived from it. Tukey group is a compact letter display from one-way ANOVA followed by Tukey HSD across the four seeds within each reporter line. Shaded rows are the matched seed and reporter pairing. Panel ANOVA: S305 reporter $F(3, 56) = 253.9$; S305I $F(3, 56) = 223.9$; S305N $F(3, 56) = 159.3$; S305E $F(3, 56) = 73.9$; all $p < 0.0001$.

| Reporter line (residue 305) | Fibril seed | n fields | Puncta-positive cells (%) | SD (%) | 95% CI (%) | Tukey group |
| --- | --- | --- | --- | --- | --- | --- |
| S305 (wild-type Ser) | S305 | 15 | 50.9 | 6.9 | 47.1 to 54.7 | a |
| S305 (wild-type Ser) | S305I | 15 | 45.4 | 5.8 | 42.2 to 48.6 | b |
| S305 (wild-type Ser) | S305N | 15 | 48.4 | 6.6 | 44.8 to 52.1 | a |
| S305 (wild-type Ser) | pS305 | 15 | 2.3 | 1.4 | 1.5 to 3.1 | c |
| S305I | S305 | 15 | 16.7 | 3.2 | 14.9 to 18.5 | c |
| S305I | S305I | 15 | 44.2 | 7.4 | 40.1 to 48.3 | a |
| S305I | S305N | 15 | 27.6 | 5.3 | 24.7 to 30.5 | b |
| S305I | pS305 | 15 | 0.0 | 0.0 | 0.0 to 0.0 | d |
| S305N | S305 | 15 | 17.5 | 2.9 | 15.9 to 19.0 | c |
| S305N | S305I | 15 | 22.6 | 4.5 | 20.1 to 25.1 | b |
| S305N | S305N | 15 | 38.5 | 7.6 | 34.3 to 42.7 | a |
| S305N | pS305 | 15 | 1.3 | 1.4 | 0.5 to 2.0 | d |
| S305E (phosphomimic) | S305 | 15 | 15.1 | 3.8 | 13.0 to 17.2 | b |
| S305E (phosphomimic) | S305I | 15 | 30.6 | 10.8 | 24.6 to 36.6 | a |
| S305E (phosphomimic) | S305N | 15 | 6.3 | 3.2 | 4.6 to 8.1 | c |
| S305E (phosphomimic) | pS305 | 15 | 0.2 | 0.5 | 0.0 to 0.5 | d |
